# Photothermal Nano-Neuromodulation Enables Distinguishable Network States in Human Cerebral Organoids

**DOI:** 10.64898/2026.12.29.776888

**Authors:** Avishek Debnath, Vipul Garg, Ajinkya Kurade, Yuxiong Liu, Paresh Shrimali, Anjali Thanathur Vinod, Yixuan Wang, Suman Chatterjee, Shantanu Chakrabartty, Baranidharan Raman, Srikanth Singamaneni

## Abstract

Human cerebral organoids generate rich spontaneous network dynamics that serve as living reservoirs for biological computation. External inputs reorganize reservoir activity that can be read out for pattern separation and recognition. Pattern recognition with reservoirs requires two properties: generation of distinct network states so that different inputs map to distinguishable neural activity, and fading memory, so that each input leaves a transient trace before the network returns to a reusable baseline. A major challenge in the field is the lack of non-invasive methods to feed external input to organoid-based neural reservoirs to exploit their computational power. To date, inputs have been delivered through fixed electrode contacts or genetic modification. Here we establish a plasmonic nanomaterial-enabled photothermal input layer for human cerebral organoids that is non-genetic, contact-free, and reversible. Optical power and illumination duration act as two independent analog parameters that provide graded control over network activity. Following each input cue, the network recovers along a cue-specific trajectory, carried by largely non-overlapping subsets of rebounding channels rather than by population firing rate, and the cue can be decoded from population activity with over 80% accuracy. Decodability peaks within ∼2 s of cue offset and decays as the network returns to baseline, defining a fading memory window whose duration is set by optical power. Using this input layer, odor-evoked responses recorded from an isolated insect antenna were translated into optical parameters that drive odor-specific reservoir state in the organoid. In addition to addressing a real-world chemical sensing problem, our results also establish a non-genetic, optical approach for organoid-based reservoir computing without detectable neuroaxonal injury.

## 1. Introduction

Human brain organoids have become powerful models of human neurodevelopment, neurological disease, and therapeutic response.^1–3^ Derived from pluripotent stem cells, these three-dimensional tissues recapitulate key features of the developing brain, including cellular diversity, spatial organization and spontaneous neuronal activity.^4^ As they mature, organoids develop coordinated network dynamics, oscillatory rhythms, and population-wide bursting,^5–7^ and these emergent dynamics have generated interest in organoids as living substrates for biological computation.^5,8,9^ Recent work has shown that electrical inputs delivered through multielectrode arrays drive organoid networks into separable activity states that support classification and prediction tasks,^9^ positioning organoids as low-energy biological computing systems.^8^

Beyond modeling development and disease, these emergent dynamics have generated interest in organoids as living substrates for biological computation.^5,7,8^ The established route is physical reservoir computing, in which a fixed nonlinear dynamical system transforms inputs into a high-dimensional state and only a simple read-out is trained.^10–12^ A reservoir is useful when it has two properties: pattern separation, so that distinct inputs produce distinguishable states, and reversibility or fading memory, so that the state carries a trace of recent inputs that decays and leaves the system reusable.^10,11^ Cerebral organoids self-organize into recurrent three-dimensional networks that support a high-dimensional landscape of states,^6^ and electrical inputs delivered through multielectrode arrays have been shown to drive them into separable states that support classification and prediction.^9^ These demonstrations position organoids as low-energy biological reservoirs.^8^

While the potential of organoid-based neural networks for pattern recognition is gaining acceptance, feeding external input to these neural reservoirs has remained a key challenge. Methods to drive organoid neural networks have received far less attention than developing methods for the read-out. Inputs are currently delivered through electrodes or optogenetic methods.^9,13,14^ Electrode arrays address the network at fixed contact sites and couple the input and recording hardware, whereas optogenetic approaches require permanent modification of the tissue. Emerging non-genetic actuators, including material-mediated optical and bioelectronic platforms, avoid these constraints but whether they modulate activity in a reproducible and graded, parametrically defined manner remains to be established.^15,16^ The open question is therefore not whether organoid states are separable, but whether a remote, non-genetic input layer can imprint input-specific, fading traces that can be read out reliably.

Nanomaterial-assisted photothermal neuromodulation offers a potential solution. Plasmonic nanostructures absorb light and convert it into localized heat, thereby altering the excitability of nearby neurons.^17–24^ In dissociated neurons and two-dimensional neural networks, photothermal stimulation can reversibly modulate activity, with the magnitude of the response determined by optical stimulation parameters.^17,25–30^ The approach has also been extended to in-vivo neural systems, where it modulates neural activity and behavior.^31–34^ Unlike electrode-based stimulation, which is restricted to fixed contact sites, optical activation of dispersed plasmonic transducers offers a route to modulation that is not limited by direct electrode-tissue contact. As such, photothermal modulation provides a remote and non-genetic strategy for neural control. Whether such an approach can reliably generate and distinguish separable network states in human cerebral organoids remains unknown.

Here we establish a plasmonic nanomaterial interface as a non-genetic optical input layer for human cerebral organoids. We generate electrophysiologically active organoids and characterize how plasmonic nanoparticles form a stable interface with the tissue. Using multielectrode recordings, we show that optical power and illumination duration act as two independent, graded input parameters and that modulation is fully reversible. We then show that distinct optical cues produce separable recovery trajectories, carried by cue-specific subsets of rebounding channels rather than by population firing rate, and that the cue can be decoded with over 80% accuracy. Decodability peaks within ∼2 s of cue offset and decays with return to baseline, defining a fading memory window whose length is set by optical power. We use this input layer to feed signals from an insect antenna onto an organoid reservoir and realize a bio-hybrid solution to chemical sensing. We show precise recognition of odor identity from organoid activity. Finally, we show that photothermal cueing does not induce significant neuroaxonal injury or astrocyte activation. Together these results establish a remote, non-genetic input layer that provides the separation and fading-memory properties required for organoid-based reservoir computing.

## 2. Results

### 2.1 Generation and electrophysiological activity of human cerebral organoids

We cultured human iPSC-derived cerebral organoids using a stepwise differentiation protocol involving embryoid body (EB) formation, neural induction, and maturation. We first aggregated human iPSCs to form EBs under low-attachment conditions, then induced neural differentiation to promote neuroepithelial organization. Subsequently, EBs were embedded in Matrigel to support three-dimensional tissue expansion and maintained under conditions that promote sustained growth. Brightfield imaging confirmed the expected morphological progression across stages, including compact iPSC colonies, formation of spherical EBs, emergence of peripheral neuroepithelial buds, and subsequent development into dense three-dimensional organoids (Fig. 1A). EBs exhibited smooth, well-defined boundaries and increased in size during early stages, while later-stage organoids displayed increased opacity and structural complexity. Immunofluorescence staining revealed ventricular-like zones lined with SOX2-positive neural progenitor zones, surrounded by TUJ1-positive neuronal regions (Fig. 1B-D, Supplementary Fig. 1). GFAP-positive cells were also observed, indicating the presence of glial populations (Fig. 1C, D). The spatial segregation of progenitor and neuronal compartments reflects organized neural tissue architecture within the organoids.

**Figure 1.**
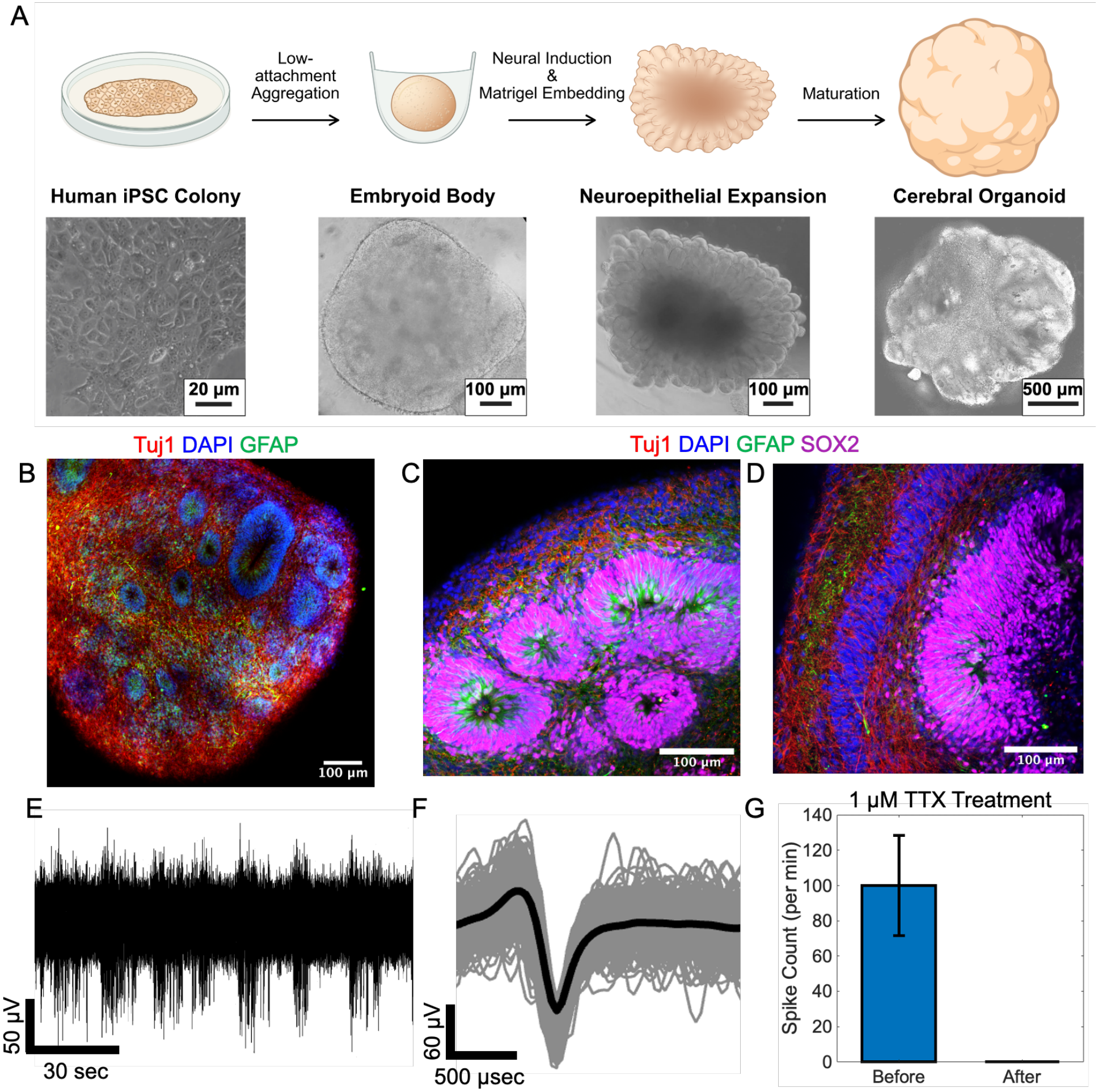
Generation and electrophysiological characterization of human cerebral organoids. (A) Schematic of cerebral organoid generation from human induced pluripotent stem cells (iPSCs) through embryoid body formation and neuroepithelial expansion development. Representative brightfield images are shown for each developmental stage. (B-D) Immunofluorescence characterization of cerebral organoids. Organoids express the neuronal marker Tuj1, astrocytic marker GFAP, and neural progenitor marker SOX2, demonstrating the presence of differentiated neural populations and organized neuroepithelial structures. (E) Representative extracellular recording from a mature cerebral organoid cultured on a multielectrode array (MEA), showing spontaneous ensemble neural activity on a representative channel. (F) Representative extracellular spike waveforms recorded from the organoid. Overlaid to show consistency (n = 100 spikes). Solid black trace represents the mean waveform. (G) Quantification of spontaneous spiking activity before and after treatment with tetrodotoxin (TTX, 1 μM). TTX abolished spontaneous activity, confirming that recorded signals originated from voltage-gated sodium channel-dependent neuronal firing. Data are presented for n = 3 organoids as mean ± SEM.

Extracellular electrophysiological recordings from three-month-old organoids plated on multielectrode arrays (MEAs) showed spontaneous, bursting-like spiking activity (Fig. 1E, Supplementary Fig. 2). Representative spike waveforms were consistent, with prominent negative deflections and reproducible shapes (Fig. 1F), confirming reliable detection of action potential events. To confirm the neuronal origin of these signals, organoids were treated with tetrodotoxin (TTX), a voltage-gated sodium channel blocker. Spiking activity was abolished following TTX treatment, confirming that the recorded signals arise from ion channel-dependent neuronal firing (Fig. 1G, Supplementary Fig. 3). Taken together, the organoids exhibit structurally organized neural architecture and robust, spontaneous spiking activity, representing morphologically intact and electrically functional three-dimensional neural networks suitable for subsequent photothermal modulation experiments.

### 2.2 Surface charge–dependent interaction of plasmonic nanoparticles with cerebral organoids

We employed plasmonic-fluors (PFs) as model nanostructures to understand the interaction of nanoparticles with cerebral organoids.^17,35^ PFs are comprised of Au@Ag nanocuboids as plasmonic nanoantennas, coated with a polymer layer as a dielectric spacer and conjugated with a near infrared dye (IR650) and bovine serum albumin (BSA) (Fig. 2A). Transmission electron microscopy revealed nanocuboids with a length of 94 ± 8 nm and a width of 47 ± 3.7 nm and a thin organic coating surrounding the plasmonic core (Fig. 2B). BSA on the surface of the PFs results in a negative surface charge (zeta potential of -32 ± 2 mV) under physiological conditions (Fig. 2C). Positively charged PFs were obtained by coating the negatively charged PFs with poly(allylamine hydrochloride) (PAH), resulting in a zeta potential of 33 ± 2 mV (Fig. 2C). The longitudinal localized surface plasmon resonance wavelength of the positive PFs exhibited a small red shift (∼8 nm) compared to the negative PFs in aqueous medium due to an increase in the local refractive index following PAH coating (Fig. 2D, Supplementary Fig. 4). Importantly, the PFs did not exhibit a significant peak broadening, indicating colloidal stability after surface modification. Furthermore, both positive and negative PFs showed comparable fluorescence intensities (Fig. 2E), indicating that PAH coating did not affect their fluorescence intensity.

**Figure 2.**
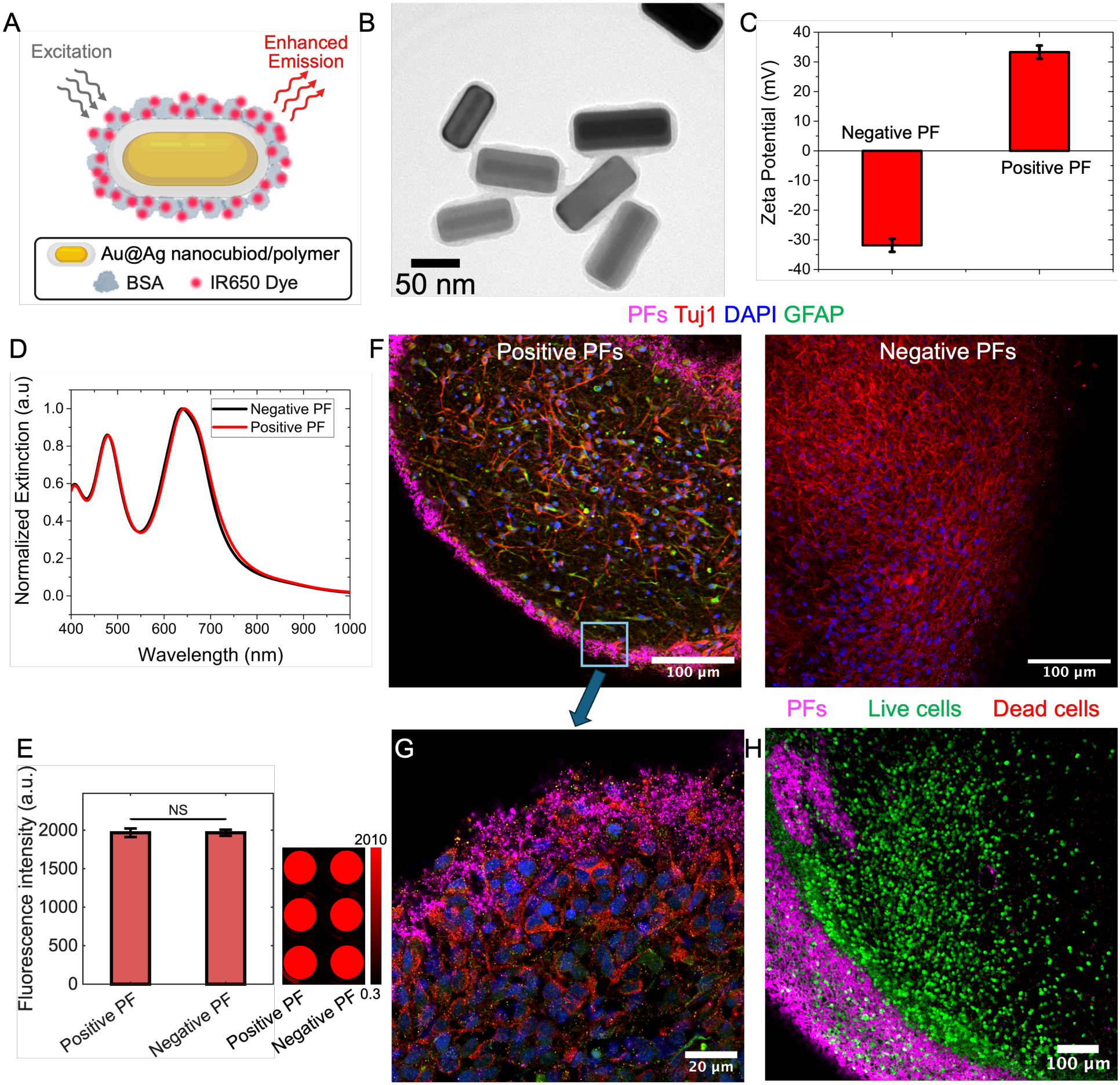
Surface charge-dependent interaction of plasmonic-fluor with cerebral organoids. (A) Schematic illustration of plasmonic-fluor (PF) nanostructures consisting of Au@Ag nanocuboids functionalized with bovine serum albumin (BSA) and fluorescent dye molecules. (B) Representative transmission electron microscopy image of plasmonic-fluor. (C) Zeta potential measurements demonstrating the generation of negatively and positively charged plasmonic-fluor through surface functionalization. (D) Extinction spectra of positively and negatively charged plasmonic-fluor showing comparable optical properties in the visible and near-infrared regions. (E) Fluorescence intensity analysis demonstrating equivalent fluorescent intensity between positive and negative PFs. (F, G) Confocal imaging of organoids exposed to positively and negatively charged plasmonic-fluors. Positively charged particles preferentially accumulated at the organoid surface, forming a dense nano-neuro interface while exhibiting limited penetration into deeper tissue regions, while negatively charged PFs shows minimal interaction with organoids. (H) Live/dead staining following particle exposure revealed minimal acute cytotoxicity associated with plasmonic-fluor interfacing. Data are presented in (C) and (E) for n = 3 samples as mean ± SEM. Statistical comparisons were performed using two-sample t-test. NS, not significant.

We next examined the interaction of PFs with cerebral organoids. We incubated three-month-old organoids with positively and negatively charged PFs (optical density 0.5 at 650 nm) overnight. Confocal imaging revealed that positively charged PFs were predominantly localized at the outer surface of the organoids, forming a dense peripheral layer (Fig. 2F, G, Supplementary Fig. 5). In contrast, negatively charged PFs showed minimal interaction with the organoids under identical conditions (Fig. 2F). The PF signal in positively charged samples was largely confined to the outer regions of the organoids, indicating a penetration of ∼40 µm into the organoid (Fig. 2G, Supplementary Fig. 5).

This interaction of positively charged PFs with organoids contrasts with primary neuronal cultures, where negatively charged nanoparticles selectively bind to neurons while positively charged particles show minimal interaction.^17^ In cerebral organoids, nanoparticle localization is primarily confined to the outer surface, suggesting that charge-dependent interactions are further shaped by transport limitations in three-dimensional tissue. To assess whether PF exposure affects cell viability, we performed live/dead staining following overnight incubation with positively charged PFs. The majority of cells remained viable, with few dead cells detected (Fig. 2H), indicating that nanoparticle interaction with the organoid does not induce significant cytotoxicity. Nanoparticle interaction with cerebral organoids is therefore governed by surface charge and spatially restricted to the organoid periphery.

### 2.3 Photothermal modulation enables graded control of cerebral organoid network activity

We next investigated whether optical excitation of the nanoparticles could remotely modulate organoid network activity. Organoids were incubated with positively charged nanoparticles, plated on multielectrode arrays, and illuminated with a 685 nm laser while extracellular neural activity was continuously recorded (Fig. 3A). To examine the effect of stimulation magnitude, we first varied the optical power while maintaining a constant illumination duration of 20 s. Representative raster plots and population firing rate traces showed progressive suppression of spontaneous network activity as optical power increased (Fig. 3B, spontaneous activity showed in Supplementary Fig. 2). This optical stimulation reduced burst occurrence and overall network activity during illumination. We noted a monotonic decrease in firing rate with increasing optical power (Fig. 3C, Supplementary Fig. 6A). Concurrently, the fraction of inhibited channels increased with optical power, indicating that suppression extended across a larger portion of the network (Fig. 3D, Supplementary Fig. 6B, C). Within individual channels, the firing-rate reduction relative to each channel’s own baseline also increased with optical power (Supplementary Fig. 6C, D). Higher illumination powers reduced the time to burst cessation (*t_stop_*) and burst amplitude during stimulation, demonstrating graded disruption of spontaneous network dynamics (Fig. 3E, F, Supplementary Fig. 6E, F).

**Figure 3.**
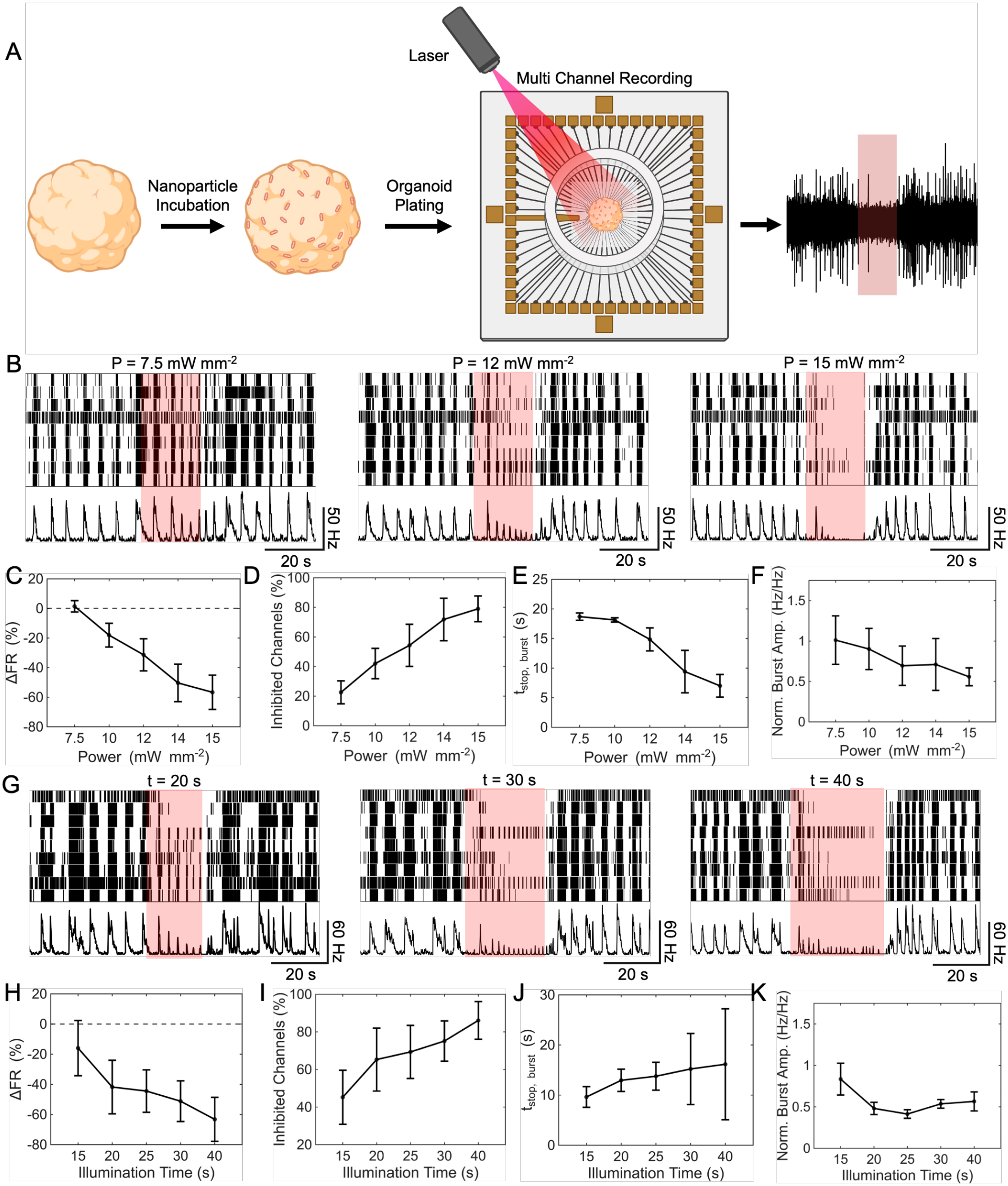
Photothermal modulation enables tunable suppression of organoid network activity. (A) Experimental workflow for photothermal neuromodulation. Organoids, incubated with positively charged PFs, were plated on MEAs and stimulated with 685 nm laser while extracellular activity was simultaneously recorded. (B) Representative raster plots and population firing rate traces during NIR stimulation at increasing optical powers. Each row corresponds to suprathreshold spiking events detected on a single electrode. Photothermal stimulation produced reversible suppression of spontaneous network bursting. (C-F) Quantification of power-dependent modulation. Increasing optical power progressively reduced firing rate (C), increased the fraction of inhibited channels (D), shortened the time required to suppress bursting activity (E), and reduced burst amplitude (F). (G) Representative raster plots and population firing rate traces during stimulation of fixed optical power (14 mW mm^-2^) and varying illumination durations. (H-K) Quantification of duration-dependent modulation. Longer illumination periods increased network suppression and the fraction of inhibited channels (H, I), while producing comparatively modest effects on burst suppression kinetics (J, K). Data are presented for n = 3 organoids as mean ± SEM.

We next investigated whether modulation strength could be controlled through illumination duration while maintaining a constant power density (14 mW mm⁻^2^). Similar to the power-dependent experiments, increasing illumination duration resulted in progressively stronger modulation of neural activity (Fig. 3G). Longer illumination durations produced larger reductions in population firing rate and in the firing rate of individual channels relative to their own baseline and increased the fraction of inhibited channels (Fig. 3H, I, Supplementary Fig. 7A-D). In contrast, burst suppression kinetics were less dependent on illumination duration, with time to burst cessation (*t_stop_*) and burst amplitude showing modest changes across the tested range (Fig. 3J, K, Supplementary Fig. 7E, F). Because the power density was the same across duration conditions, population bursting was suppressed within a comparable time range, and burst kinetics therefore showed a weaker dependence on duration. Longer illumination instead lowered the time-averaged firing rate and increased the fraction of inhibited channels. Organoids illuminated without PFs showed no significant inhibition at the highest optical power (15 mW mm^-2^) and longest illumination duration (40 sec), indicating that PFs act as the photothermal transducers for modulation (Supplementary Fig. 8). Together, these results demonstrate that photothermal stimulation enables remote and graded modulation of cerebral organoid activity. Both illumination power and duration served as distinct tunable parameters for controlling the magnitude of network modulation.

### 2.4 Distinct recovery trajectories enable decoding of photothermal inputs

An important requirement for programmable neural systems is the ability to reversibly transition between activity states.^8,9,14^ We investigated the recovery of organoid network activity following photothermal modulation. Representative neural recordings from organoids showed suppression of spontaneous bursting during illumination, followed by a gradual re-emergence of network bursts after termination of the optical stimulus (Fig. 4A). Recovery was quantified using burst-based metrics: recovery time (interval from stimulus offset to the first burst exceeding 75% of the median baseline burst amplitude), normalized burst amplitude, and channel recruitment (fraction of active channels participating in each burst). Although burst amplitude and mean firing rate are both derived from the population firing rate (mean across active channels in 50 ms bins), they report different aspects of network activity. The mean firing rate averages this trace over the entire epoch and reflects total spike output, whereas burst amplitude, the peak population firing rate within a burst, increases with the number of channels firing within the same 50 ms bin. Therefore, burst-based metrics capture coordinated, network-wide activity that the mean firing rate alone does not resolve.^6,36^

**Figure 4.**
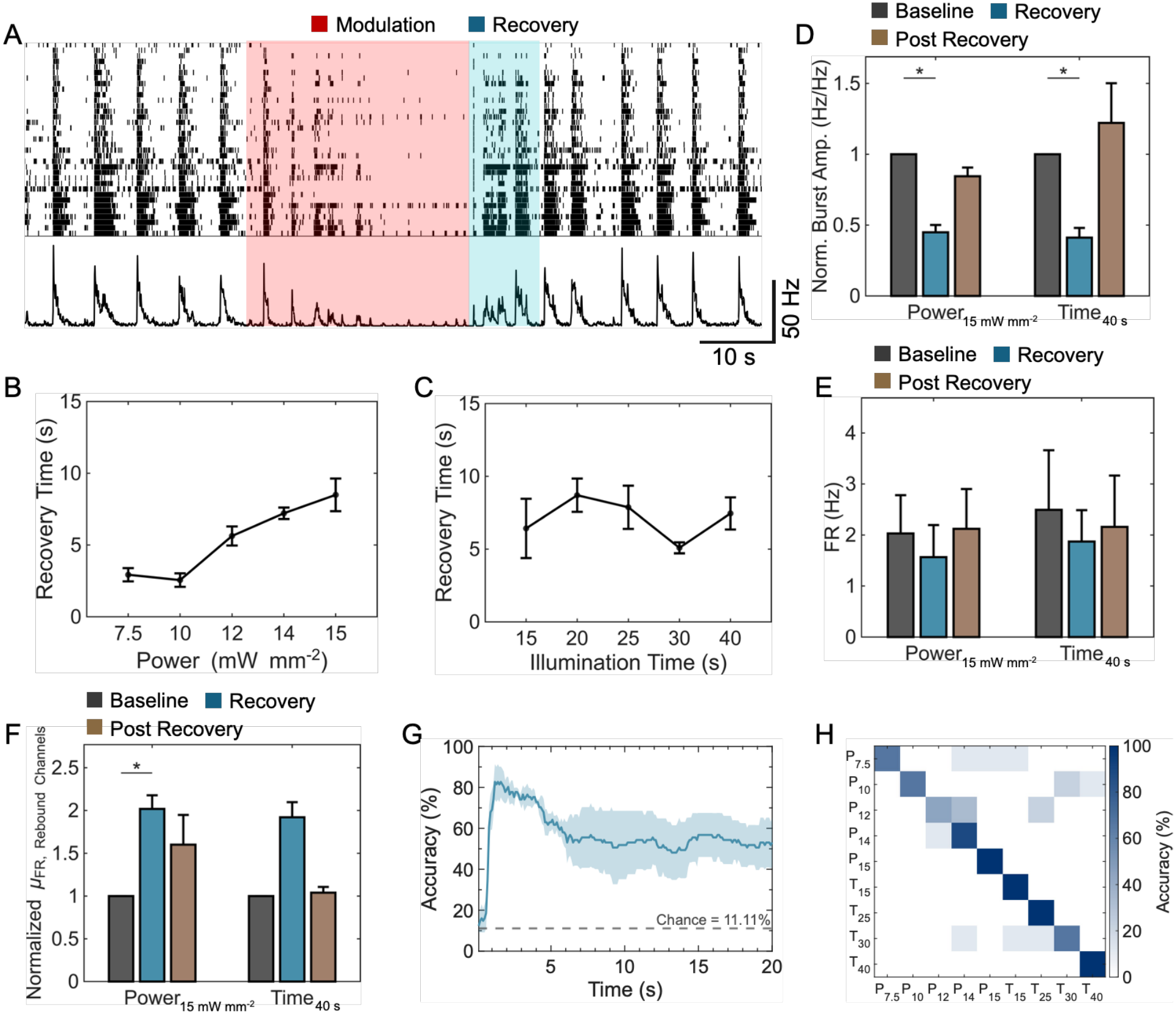
Distinct photothermal inputs drive distinguishable recovery states in cerebral organoid networks. (A) Representative raster plot and population firing rate trace showing baseline activity, photothermal modulation, and post-stimulation recovery. (B, C) Recovery time as a function of optical power at a fixed illumination duration of 20 s (B), and as a function of illumination duration at a fixed optical power of 14 mW mm⁻² (C). Recovery time generally increased with optical power, whereas illumination duration had a smaller effect. (D-F) Recovery metrics for the highest optical power (15 mW mm⁻², 20 s; Power) and the longest illumination duration (14 mW mm⁻², 40 s; Time). Results for all other stimulation conditions are shown in Supplementary Figs. 9 and 10. (D) Normalized burst amplitude during the baseline, recovery, and post-recovery epochs. Burst amplitude was transiently reduced during recovery and returned toward baseline in the post-recovery epoch. (E) The population mean firing rate remained similar across the baseline, recovery, and post-recovery epochs. The mean population firing rate therefore did not capture the stimulus-dependent changes in coordinated network activity. (F) Baseline-normalized firing rate of rebound channels, defined as channels whose firing rate rose more than 30% above baseline during recovery. Rebound firing was elevated during recovery and declined toward baseline in the post-recovery epoch. (G) Cumulative classification accuracy of recovery activity across all nine stimulation conditions, plotted as a function of time after stimulation offset. Accuracy peaked within the first ∼2 s of recovery. The dashed line marks chance level (11.11%). (H) Confusion matrix for all stimulation conditions at the peak decoding time point in early recovery (<2 s). P denotes optical power in mW mm⁻² at fixed illumination time of 20 s, and T denotes illumination duration in s at fixed optical power of 14 mW mm⁻². The 14 mW mm⁻², 20 s condition belongs to both series and is labeled P_14_. Data are presented as mean ± SEM for n = 3 organoids. Statistical comparisons used paired two-tailed t-tests with Holm-Bonferroni correction; *P < 0.05.

We first examined the influence of stimulation parameters on recovery dynamics. The time required for burst recovery increased with illumination power (Fig. 4B, Supplementary Fig. 9A), indicating progressively stronger perturbation of network activity at higher power densities. In contrast, recovery time was less dependent on illumination duration (Fig. 4C, Supplementary Fig. 9D), consistent with the modest effect of duration on burst suppression kinetics during stimulation itself (Fig. 3J, K). Despite these differences, all stimulation conditions eventually recovered spontaneous bursting activity.

We next quantified network activity during the recovery period. During the recovery period, fewer channels participated in each population burst (reduced channel recruitment), and normalized burst amplitude (peak population firing rate within a burst, relative to the baseline burst amplitude) was correspondingly reduced. Both returned to baseline in the post-recovery period (Fig. 4D, Supplementary Fig. 9B, C, E, F). In contrast, population firing rates showed substantially smaller differences among stimulation conditions and remained similar across the baseline, recovery, and post-recovery epochs (Fig. 4E, Supplementary Fig. 10A, F). When each channel was compared with its own baseline firing rate, a subset of channels showed increased firing during recovery following photothermal modulation (Fig. 4F; Supplementary Figs. 10B, C, G, H). We refer to these as rebound channels. This rebound activity partially compensated for inhibited channels, resulting in similar mean population firing rates even though fewer channels fired together during population bursts. Importantly, the rebound channels show low similarity for different modulation inputs, indicating that different subsets of channels are responding due to difference in modulation strength (Supplementary Fig. 10D, E, I, J). These observations suggest that different photothermal inputs drive the network through distinct post-stimulation recovery trajectories before converging back to similar baseline activity (Supplementary Fig. 12).

We next asked whether these transient recovery states retain information about the preceding optical input. To address this question, we treated each stimulation condition from the parametric study as an independent input class and classified neural activity using a leave-one-trial-out cosine template-matching approach. We evaluated classification accuracy cumulatively throughout the post-modulation period. Decoding performance increased rapidly following stimulation and reached a maximum within the first few seconds (∼2 sec) of recovery, exceeding 80% classification accuracy, well above the chance (11.11%) (Fig. 4G, Supplementary Fig. 11A, B). This result indicates that stimulation-dependent network states are most distinguishable immediately after photothermal modulation. Across all stimulation conditions, rebound channel identity showed low pairwise similarity (Supplementary Fig. 11C, D, E), indicating that distinct power and duration combinations recruited largely non-overlapping subsets of channels during recovery and drive the network distinct recovery trajectories (Supplementary Fig. 12). This condition-specific rebound recruitment may contribute to the discriminability of recovery states, in addition to differences in overall inhibition and burst dynamics. Consistent with this interpretation, the confusion matrix generated at the peak decoding time point showed strong discrimination among stimulation conditions, with a confusion matrix that is predominantly diagonal (i.e., correct recognition; Fig. 4H).

### 2.5 Tapping distinct neural network recovery states for an olfactory pattern recognition task

The retention of input-specific information in recovery states suggested that external signals, once parameterized as combinations of optical power and illumination duration, could also be distinguished from organoid network activity. This result suggests a simple approach for feeding in external inputs and using the organoid neural network activity for pattern recognition. To test whether this is indeed feasible, we defined a simple odor-recognition task. Responses from a locust antenna was used as a transducer for converting information about different odorants into an electrical neural signal. This neural signal is a measure of the summed activity across a large populations of broadly tuned receptor neurons in the antenna that detect odors at low concentrations and discriminate them through combinatorial activation patterns.^32,37,38^ The locust antenna contains more than 50,000 olfactory receptor neurons (ORNs) that together encode odor identity.^38,39^ We used electroantennogram (EAG) recordings from an isolated locust antenna to five chemically diverse odors, including alcohols, aldehydes, and an ester: hexanol (Hex), benzaldehyde (Bza), citral (Cit), isoamyl acetate (Iaa), and cyclohexanol (Cyhex) (Fig. 5A, B).^40^ The peak amplitude and rising slope of each response, which describe the magnitude and kinetics of receptor response, respectively, were linearly mapped onto optical power and illumination duration, the two parameters that independently controlled network suppression (Supplementary Fig. 13A). Both parameters were mapped within the ranges characterized in Fig. 3 and 4 (optical power: 7.5 mW mm^-2^ to 15 mW mm^-2^ and illumination time: 15 s to 35 s). Cit evoked no response and was assigned to the lowest power and shortest duration (7.5 mW mm⁻², 15 s). Each mapped input was delivered five times to each organoid, and recovery activity was classified using the leave-one-trial-out cosine template matching approach. Decoding accuracy exceeded 80% within the first few seconds of recovery (∼2 sec), well above chance (20%) (Supplementary Fig. 13B, C), and the confusion matrix showed most predictions along the diagonal (Fig. 5C). Odor-evoked responses can therefore be encoded as photothermal inputs, and odor identity can be recovered from the resulting organoid network states with high accuracy.

**Figure 5.**
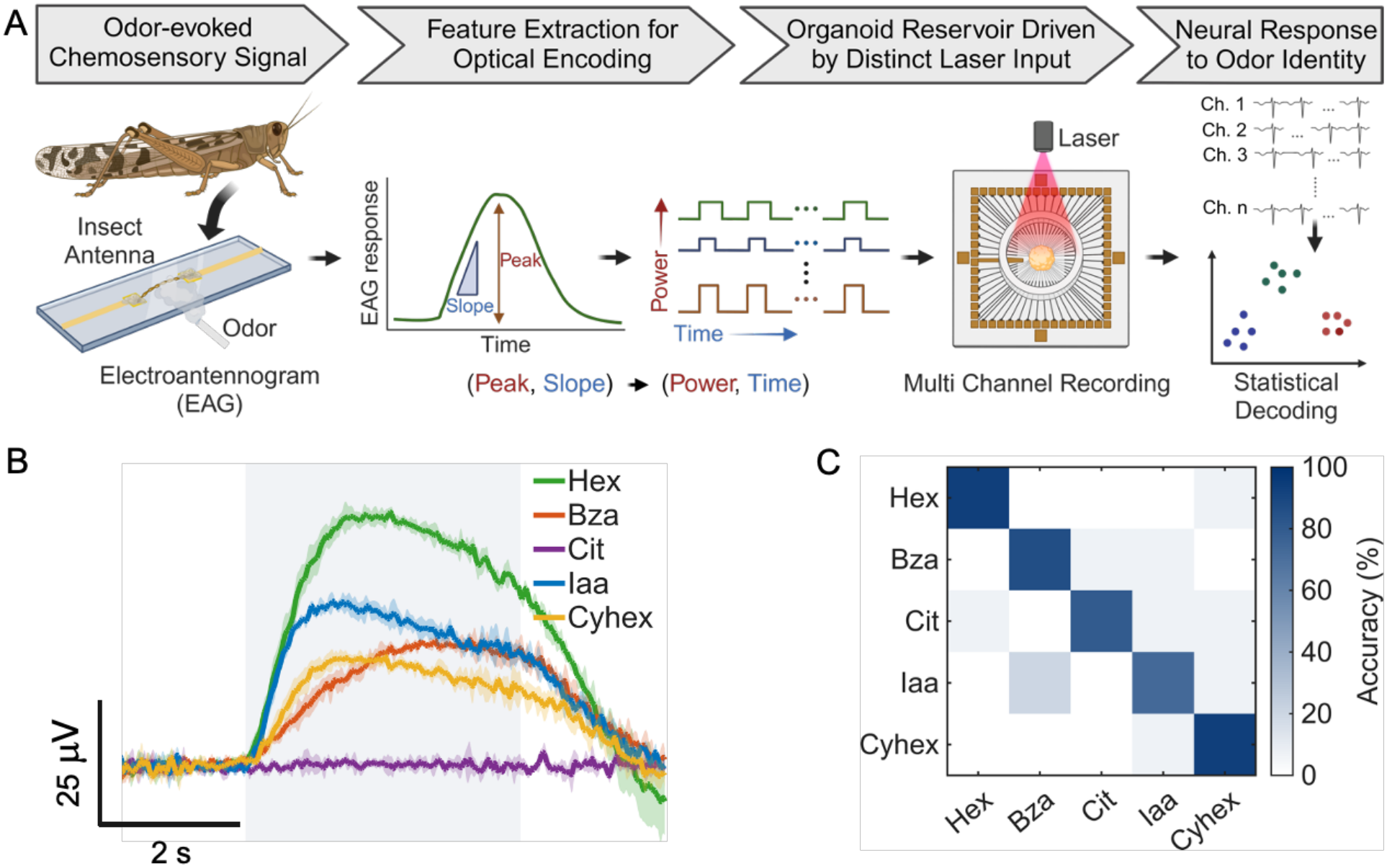
Photothermal modulation maps odor-evoked responses onto cerebral organoids. (A) Schematic representation of the experimental method. The electroantennogram (EAG) signals were collected from isolated locust antenna for five odors, namely 1% hexanol (Hex), 1% benzaldehyde (Bza), 1% citral (Cit), 1% isoamyl acetate (Iaa), and 1% cyclohexanol (Cyhex). EAG signals were then mapped onto laser power and illumination time and presented on cerebral organoids as photothermal inputs; (B) Odor-evoked EAG responses (mean ± SD of five trials per odor); (C) Confusion matrix showing classification performance across all stimulation conditions (mapped from the EAG responses), showing that organoid neural responses can distinguish odor-driven photothermal inputs. Classification was performed on the first 1.15 s of recovery using 50 ms bins, with five trials per mapped input, and is presented as the mean of n = 3 organoids.

Together, these results demonstrate that photothermal modulation drives cerebral organoids into reversible and distinguishable network states. Different optical inputs produce distinct recovery trajectories that can be decoded from transient network activity before the network returns to its baseline state. Mapping odor-evoked sensory responses as optical inputs generated unique and distinguishable patterns of organoid activity. The ability to remotely induce, reverse, and identify stimulation-dependent network states highlights the potential of photothermally modulated organoids as remotely addressable neural systems.

### 2.6 Photothermal modulation does not induce significant neurodegeneration

The utility of photothermally modulated organoids as programmable neural systems depends on whether the modulation preserves tissue integrity. Our results showed that network bursting recovered after every stimulation condition (Fig. 4) and that PFs incubation alone was not acutely cytotoxic (Fig. 2H). We further examined whether photothermal modulation induced cellular injury by measuring two established markers released into the culture medium: neurofilament light chain (NfL), a neuronal cytoskeletal protein released after axonal injury, and glial fibrillary acidic protein (GFAP), an astrocytic intermediate filament protein released after astroglial injury or activation.^41–43^ Organoids were assigned to three groups (n = 6 organoids per group): PF-incubated organoids with photothermal modulation (laser + NPs), PF-incubated organoids that were not illuminated (NPs), and pristine organoids that received identical illumination (laser). All organoids were cultured on MEAs for one week, and modulation was performed after an overnight half medium change, at the highest stimulation parameters used in this study (15 mW mm^-2^, 40 s). Culture medium was collected immediately before modulation and 24 h and 48 h after modulation, and NfL and GFAP concentrations were quantified by a multiplexed plasmonic fluor-linked immunosorbent assay (PFLISA) (Fig. 6A, B).^43^ Absolute concentrations varied among individual organoids and increased over 48 h in all three groups, including the two control groups (Supplementary Fig. 14). This increase is consistent with accumulation of secreted proteins in the culture medium rather than the effect of photothermal modulation. To account for these differences, we calculated the relative fold change over each 24 h interval, from baseline to 24 h and from 24 h to 48 h. The relative fold changes in NfL and GFAP in photothermally modulated organoids did not differ significantly from either control group in either interval (Fig. 6C, D). Therefore, photothermal modulation at the highest stimulation parameters did not induce significant neurodegeneration over 48 h beyond that observed in the control groups.

**Figure 6.**
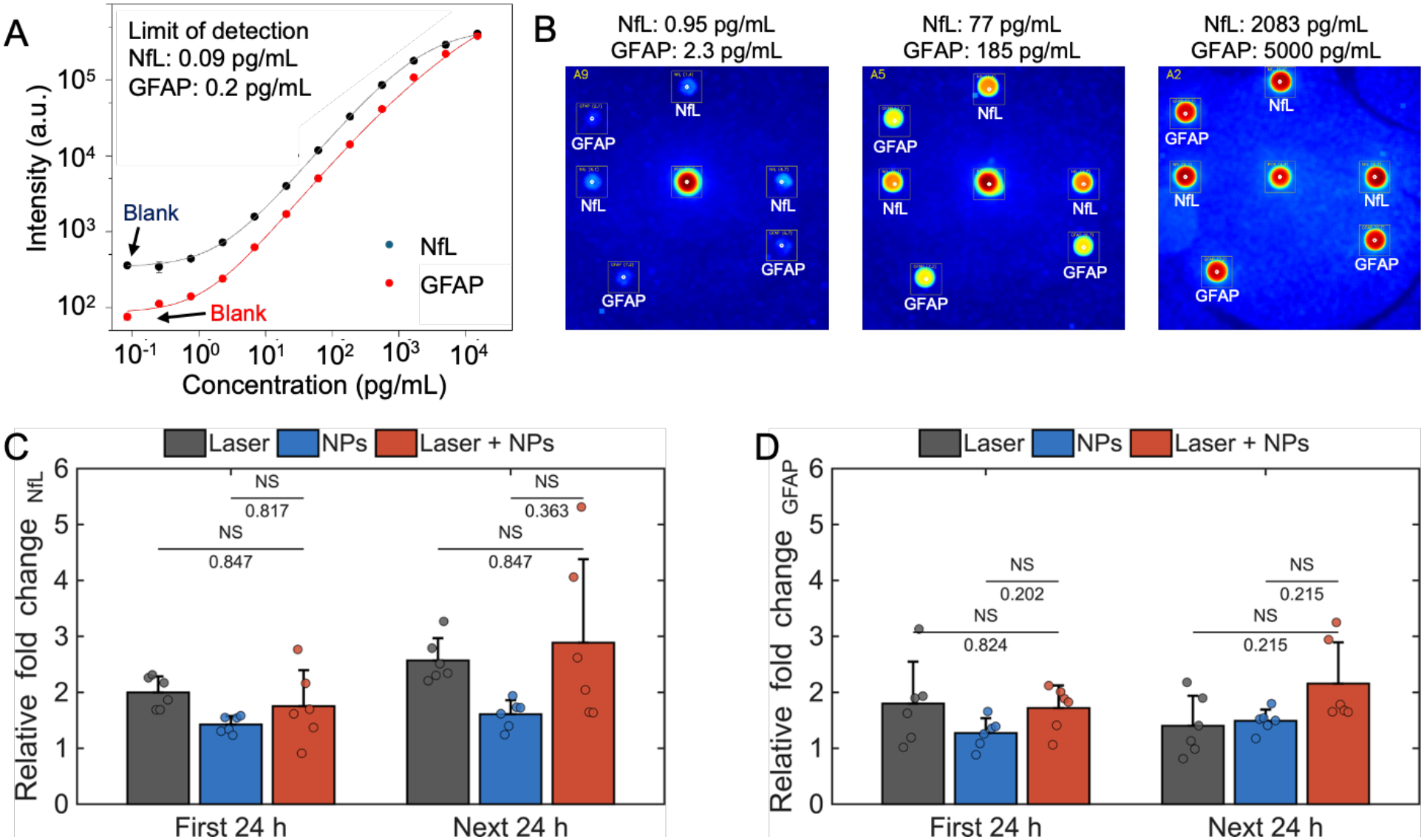
Photothermal modulation induces no significant neurodegeneration. (A) Calibration curve for neurofilament light chain (NfL) and glial fibrillary acidic protein (GFAP) multiplex p-FLISA assay; (B)Representative fluorescence images for three different concentrations of NfL and GFAP from the p-FLISA assay; (C) Relative concentration changes for NfL in every 24 hours; (D) Relative concentration changes for GFAP in every 24 hours. The experiment was performed for three independent groups (n = 6 organoids/conditions): pristine organoid with laser modulation (laser), NPs incubated organoids (NPs), and NPs incubated organoids with laser modulation (laser + NPs). Statistical comparisons were performed using two-tail two-sample t-tests with Holm-Bonferroni correction; NS: not significant.

In sum, our results establish a generalizable approach for solving complex pattern recognition problems with organoid based reservoir networks.

## 3. Discussion

This study explores a non-genetic photothermal strategy for remote and reversible modulation of human cerebral organoids. We generated electrophysiologically active organoids, established a stable plasmonic nanoparticle interface, and showed that distinct optical inputs, including inputs mapped from odor-evoked sensory responses, drive the network into separable transient states that can be decoded from recovery activity without significant neurodegeneration. Together, these findings show that remote optical stimulation can produce distinguishable network responses in three-dimensional human neural tissue.

Surface charge strongly influenced the nanoparticle-organoid interactions. Positively charged nanoparticles associated robustly with the organoid surface, whereas negatively charged nanoparticles showed minimal interaction. This differs from our previous observations in dissociated primary neurons, where negatively charged nanoparticles preferentially bound to neurons.^17^ In the organoid, the stronger binding of positively charged particles is consistent with electrostatic interaction between positively charged nanoparticles and the negatively charged plasma membrane.^44^ The contrasting behavior observed in dissociated neurons suggests that nanoparticle interactions in neuronal cultures may be influenced by neuron-specific membrane-associated proteins, extracellular matrix components, or other surface-associated factors that are not dominant determinants of nanoparticle association in the organoid environment.

A second feature of the nano-neuro interface was the spatial confinement of nanoparticles to the organoid periphery. Even strongly binding positively charged nanoparticles remained largely restricted to the outer cell layers and showed limited penetration into the core. This localization is consistent with the transport limitations characteristic of compact, non-vascularized organoids, where diffusion of oxygen, nutrients, and exogenous materials decreases with distance from the surface.^2,45^ Consequently, photothermal coupling was concentrated at the organoid boundary. Although sufficient to modulate network activity in the present study, future strategies aimed at broader volumetric modulation may require improved particle distribution throughout the tissue. Potential approaches include reducing nanoparticle size to enhance diffusion and employing micro-engineered organoid architectures, such as scaffold-supported or three-dimensionally structured organoids, that improve internal transport and accessibility.^45^

Photothermal modulation produced graded and reversible suppression of network activity. Increasing either illumination power or stimulation duration progressively reduced firing rate, increased the fraction of inhibited channels, and disrupted population bursting. We and others have reported similar photothermally triggered suppressive effects across multiple neural systems, generally attributed to temperature-dependent changes in neuronal excitability.^25–27^ Depending on the stimulation regime, local heating can excite or suppress neuronal activity through capacitive membrane currents or accelerated kinetics of temperature-sensitive and voltage-gated channels, respectively.^25,26,46^ The suppression observed here is consistent with the latter, in which accelerated voltage-gated potassium currents oppose depolarization and block action potential generation.^47,48^ While the population-level response was dominated by graded suppression, a minority of channels showed increasing firing with increasing stimulation strength (Supplementary Fig. 6C, D; Supplementary Fig. 7C, D). This may originate from disinhibition of excitatory neurons following suppression of local inhibitory circuits.^49^ Although we do not investigate the precise cellular mechanism here, the monotonic relationship between optical input and network-averaged suppression establishes photothermal stimulation as a graded, controllable perturbation of the underlying neural network. Importantly, optical power and stimulation duration could be tuned independently to provide graded control over network suppression, enabling reversible modulation of spontaneous activity.

Recovery from photothermal perturbation revealed network reorganization that was not captured by the mean firing rate alone. Mean population firing rate remained similar across baseline, recovery, and post-recovery epochs, in part because rebound activity in a subset of channels compensated for persisting inhibition in others. In contrast, population bursts recruited fewer channels and reached lower amplitudes during recovery before returning toward baseline. Because burst amplitude increases with the number of channels firing within the same 50 ms bin, whereas the mean firing rate reflects total spike output averaged over the entire epoch, this recovery trajectory indicates that photothermal stimulation transiently reduces coordinated, network-wide firing while overall spike output is maintained.

Recovery dynamics also retained information about the corresponding optical input, and the two stimulation parameters (power and duration) shaped recovery in distinct ways. Recovery time increased monotonically with optical power, indicating that stronger perturbations displaced the network further from baseline and required progressively longer reorganization before spontaneous bursting was restored. In contrast, recovery time depended less on stimulation duration. At a fixed power density, population bursting was suppressed within a comparable time range across durations, whereas longer illumination mainly extended the period of suppression, lowering the time-averaged firing rate and increasing channel inhibition. Because recovery time is defined by the return of population bursts, its weak dependence on duration is consistent with the weaker effect of duration on burst kinetics. Despite this limited effect on aggregate burst kinetics, stimulation duration remained highly decodable from recovery activity. This finding was consistent with low pairwise similarity of rebound channel identity, observed not only across duration conditions but also across power and combined power-duration conditions (Supplementary Fig. 10D, E, I, J; Supplementary Fig. 11D, E), indicating that channel-level identity contributes broadly to encoding stimulus-specific information, independent of its effect on aggregate burst magnitude. Most importantly, stimulation conditions could be decoded from recovery activity with accuracy above 80%, with performance peaking within the first few seconds after stimulation. This temporal profile suggests that early recovery represents a transient trace of the corresponding perturbation, during which stimulation history remains encoded in network activity. The resulting separability of recovery trajectories demonstrates that distinct optical inputs place the network into distinguishable transient states that remain readable over a finite time window.

To demonstrate application to solving real-world pattern recognition problems, we mapped odor-evoked responses onto photothermal parameters for modulating organoid network activity. The peak amplitude and rising slope of each EAG response describe the magnitude and kinetics of receptor responses, and these two features were mapped onto optical power and illumination duration, the two parameters that independently controlled network suppression.^50–52^ Each odor was therefore represented by a distinct optical input, and these inputs were decoded from recovery activity with accuracy above 80%. Because odor identity was carried by the mapped optical parameters, this result reflects the ability of the organoid network to separate distinct photothermal inputs, and not odor processing by the organoid itself. This demonstration shows that the separable network states described above can be used to encode and recover information originating from a biological sensor. Future studies with larger odor panels and additional EAG features can extend this approach to more complex sensory inputs and fully tap into distinct reservoir states of the organoid neural network.

It is worth noting that the neural response traces reported here are transient: every cue-specific response trajectory recovered back onto a common resting state, and the templates used for read-out reside in the decoder rather than in the tissue itself. Whether an organoid network can also store patterns, so that a partial or corrupted cue retrieves a complete state (i.e. a content-addressable memory), remains to be explored. Recent theory proposes that networks of neurons and astrocytes can implement dense associative memories with high capacity, with astrocytic processes providing the higher-order coupling and slow Ca²⁺ dynamics serving as the memory variable.^53^ The organoids used here contain GFAP-positive astrocytes, and the photothermal input layer, which perturbs temperature-sensitive processes in both neurons and glia, provides a way to deliver partial cues and to expand the cue space. Testing degraded-cue retrieval, measuring how many distinguishable states a network of a given size supports, and manipulating astrocytes directly will be required as the complexity of the pattern recognition problem to be solved increases.

For practical applications, viability of organoid neural networks for longer operational periods would be essential. Therefore, we examined whether photothermal modulation caused significant neurodegeneration or neuronal death. Live/dead cell imaging of the organoids after PFs incubation did not indicate significant cell death. In addition, NfL and GFAP concentrations in the medium increased over 48 h in all three groups, including organoids that were not illuminated. This increase in the soluble biomarkers is consistent with accumulation of released proteins in the small culture volume (∼400 µL), as only 50 µL of medium was replaced at each collection. Baseline concentrations also varied among organoids, which may reflect differences in organoid size and uneven evaporation from the small medium volume. Because these factors were common to all groups, they do not affect the comparison between photothermally modulated and control organoids. Normalization to the preceding time point further accounted for baseline differences, and the relative fold changes remained similar across all three groups. Consequently, photothermal modulation at the highest optical power and longest illumination duration used in this study (15 mW mm^-2^, 40 s) did not cause significant neuroaxonal or glial injury over 48 h. Future studies with larger experimental groups and longer time courses will further establish the long-term safety of this approach.

In sum, our study establishes the feasibility of photothermal modulation as a remote, reversible and tissue-safe (no detectable increase in NfL and GFAP release over 48 hours after a single session) mechanism to imprint separable, fading memory traces of parametric inputs in human cerebral organoids, expanding the toolkit for organoid-based biocomputation and biohybrid sensing.

## Data availability

The datasets generated during and/or analyzed during the current study are available from the corresponding author on reasonable request.

## Code availability

The codes used for data analyses are available from the corresponding authors upon reasonable request.

## Acknowledgements

The authors acknowledge support from the Air Force Office of Scientific Research (FA95502310461) and the National Science Foundation (CBET-2331330). The authors thank Washington University for support through the Digital Organoid Initiative and the Institute of Materials Science and Engineering (IMSE) for providing access to material characterization facilities. We created all schematics using BioRender. All the plots were created using MATLAB and Origin (OriginLab).

## Author Information

## Authors and Affiliations

**Department of Mechanical Engineering and Materials Science, St. Louis, MO, 63130, USA**

Avishek Debnath, Yuxiong Liu, Anjali Thanathur Vinod, Paresh Shrimali & Srikanth Singamaneni

**Institute of Materials Science and Engineering, Washington University in St. Louis, St. Louis, MO, 63130, USA**

Vipul Garg, Ajinkya Kurade, Yixuan Wang & Srikanth Singamaneni

**Department of Biomedical Engineering, Washington University in St. Louis, St. Louis, MO, 63130, USA**

Baranidharan Raman, Suman Chatterjee, Shantanu Chakrabarty & Srikanth Singamaneni

**Department of Electrical and System Engineering, Washington University in St. Louis, St. Louis, MO, 63130, USA**

Shantanu Chakrabarty & Baranidharan Raman

## Contributions

SS, BR, Shantanu C, and AD conceived the project. AD, SS, and BR designed the experiments. AD performed most of the experiments with AK. VG, YW, and AD modified and characterized the nanoparticles. YL, AK, AD, and ATV generated and maintained a cerebral organoid from human iPSCs. AK, VG and PS performed the immunohistochemistry, and immunofluorescence imaging. AD, AK and Suman C performed neural recordings. YL performed the multiplexed immunoassays. AD did neural and assay analysis. AD wrote the first draft of the manuscript with input from SS, BR, and SC. All authors read and commented on the manuscript.

## Corresponding Authors

Correspondence to Srikanth Singamaneni.

## Supporting Information

Experimental section Supplementary figures

