## Supporting Information for "Photothermal Nano-Neuromodulation Enables Distinguishable Network States in Human Cerebral Organoids"


### Experimental section

#### Human stem cell culture

We obtained a human induced pluripotent stem cell line (AN1.1) from Human Cells, Tissues, and Organoids Core (hCTO), Washington University in St. Louis, MO, USA. The stem cells were cultured as per the guidelines from hCTO. AN1.1 cells were cultured on Matrigel (cat. 354277, Corning) coated T-25 flasks with mTESR medium (cat. 100-0276, STEMCELL Technologies) in a humidified incubator at 37°C and 5% $CO_2$ with regular medium changes every 2 days. The confluent cells were passaged using Gentle Cell Dissociation Reagent (cat. 100-0485, STEMCELL Technologies).

#### Cerebral organoid culture

Human induced pluripotent stem cells (hiPSCs) were differentiated into cerebral organoids using the STEMdiff™ Cerebral Organoid Kit (cat. 08570, STEMCELL Technologies) according to the manufacturer’s protocol. Briefly, hiPSCs were dissociated and seeded into ultra-low attachment 96-well plates to generate embryoid bodies (EBs). EBs were cultured in EB formation medium for 5 days, transferred to induction medium for neural induction. After neural induction, EBs were embedded in Matrigel and cultured in expansion medium for 3 days. Organoids were then transferred to maturation medium and maintained on an orbital shaker at 37°C with 5% $CO_2$. The medium was exchanged every 3–4 days. Organoids were cultured for up to 3-3.5 months prior to experimental use. Mature organoids developed characteristic neuroepithelial structures, dense cellular cores, and cortical-like organization consistent with previously reported cerebral organoid cultures.

### Synthesis of positively charged PFs

PF-650, comprising IR-650 as the molecular fluorophore and Au@Ag nanocuboids as the plasmonic core, was provided by Brightest Bio LLC (MO, USA). PFs were prepared following a previously reported procedure.[1] Owing to the presence of bovine serum albumin (BSA) on the particle surface, the PFs possess a negative surface charge under physiological conditions. To generate positively charged PFs, the negatively charged particles were coated with the cationic polyelectrolyte poly(allylamine hydrochloride) (PAH; cat. 43092, Alfa Aesar) through electrostatic adsorption.[2] Briefly, 10 mL of PF suspension (optical density ≈ 2) was centrifuged three times at 6000 rpm and resuspended in alkaline nanopure water (pH 10) to remove residual salts from the storage buffer. The purified PF suspension was then added dropwise to 10 mL of PAH solution (0.2% w/v in water, pH adjusted to 10 using 1 M NaOH) under vigorous stirring. The mixture was subsequently sonicated for 1 h at room temperature in the dark. Following coating, the PAH modified PFs were washed twice with nanopure deionized water (resistivity > 18.2 MΩ cm) by centrifugation at 6000 rpm and finally resuspended in deionized water for subsequent experiments.

### Material characterization

Transmission electron microscopy (TEM) imaging was performed using a JEOL JEM-2100F field emission transmission electron microscope. For TEM analysis, a droplet of the plasmonic nanostructure suspension was deposited onto carbon coated copper grids (Carbon Type B, 200 mesh; Ted Pella, USA) and allowed to dry prior to imaging. Optical extinction spectra were collected using a Shimadzu UV-1800 UV-visible spectrophotometer. Surface charge measurements were conducted by determining the zeta potential with a Malvern Zetasizer Nano ZS instrument. Large area fluorescence images were acquired using an Odyssey CLx imaging system (LI-COR Biosciences).

### Organoids incubation with PFs

Positively and negatively charged PFs were diluted in organoid maturation medium to a final optical density (OD) of 0.5. Three-month-old cerebral organoids were incubated with the PF suspension overnight under orbital rotation at 37 °C and 5% $CO_2$. After incubation, organoids were washed with prewarmed maturation medium and either transferred for MEA recordings or processed for immunofluorescence analysis.

### Cryosectioning and immunofluorescence staining of organoids

Organoids were washed three times with phosphate-buffered saline (PBS) and fixed in 4% paraformaldehyde (PFA) overnight at 4°C. Following fixation, samples were rinsed three times with PBS and cryoprotected by sequential incubation in 15% sucrose at room temperature until the organoids sank, followed by incubation in 30% sucrose overnight at 4°C.

For cryoembedding, organoids were incubated in a solution containing 7.5% gelatin and 10% sucrose at 37°C for 1 h. Organoids were then transferred into cryomolds, oriented appropriately, and rapidly frozen in 2-methylbutane cooled with liquid nitrogen. Embedded samples were stored at −20°C until cryosectioning. Frozen organoids were sectioned at a thickness of 50 μm using a cryostat, and sections were collected onto glass slides for immunofluorescence staining.

For immunofluorescence staining, sections were rehydrated in PBS and blocked for 1-1.5 h at room temperature using a blocking solution consisting of 1% horse serum, 5% bovine serum albumin (BSA), and 0.3% Triton X-100 in PBS. Primary antibodies were diluted in antibody dilution buffer containing 1% BSA, 1% normal donkey serum (or horse serum), 0.3% Triton X-100, and 0.01% sodium azide in PBS and incubated with the sections overnight at 4°C in a humidified chamber protected from light.

Following primary antibody incubation, sections were washed three times with PBS for 15 min each and incubated with the appropriate fluorescent secondary antibodies for 1-1.5 h at room temperature. After washing with PBS, sections were mounted using ProLong Gold Antifade Mountant containing DAPI (Invitrogen) and coverslipped for fluorescence imaging. All staining procedures following primary antibody incubation were performed under reduced-light conditions to minimize photobleaching.

### Whole-Mount immunofluorescence staining of organoids

Organoids were washed three times with phosphate-buffered saline (PBS) and fixed in 4% paraformaldehyde (PFA) overnight at 4°C. Following fixation, samples were washed with PBS and blocked in a solution containing 1% horse serum and 0.3% Triton X-100 overnight at 4°C.

For immunostaining, organoids were incubated with primary antibodies diluted in antibody dilution buffer consisting of 1% bovine serum albumin (BSA), 1% donkey serum, 0.3% Triton X-100, and 0.01% sodium azide in PBS. Primary antibody incubation was performed for 3 days at 4°C on a slow rotator. Following incubation, organoids were washed extensively with PBS and subsequently incubated with the appropriate fluorescent secondary antibodies for 24 h at 4°C on a slow rotator. Samples were then washed again with

PBS and incubated overnight with DAPI at 4°C for nuclear staining. All staining procedures following primary antibody incubation were performed under reduced-light conditions to minimize photobleaching.

For optical clearing, stained organoids were dehydrated through a graded ethanol series (50%, 70%, 100%, and 100%) for 2 h at each step. Dehydrated organoids were then transferred to a benzyl alcohol/benzyl benzoate (BABB) clearing solution consisting of one part benzyl alcohol and two parts benzyl benzoate and incubated until optically transparent. Cleared organoids were imaged using a confocal microscope.

### Cell viability assessment

To assess acute cytotoxicity following nanoparticle treatment, cerebral organoids were incubated overnight with positively charged plasmonic fluors (PFs) in organoid culture medium at 37°C and 5% $CO_2$. Following incubation, organoids were stained using a LIVE/DEAD Viability/Cytotoxicity Kit (cat. L3224, Thermo Fisher Scientific) according to the manufacturer’s instructions. Briefly, organoids were incubated with calcein-AM and ethidium homodimer-1 to label live and dead cells, respectively. After staining, organoids were washed with phosphate-buffered saline (PBS) and immediately imaged without fixation. Fluorescence imaging was performed using a confocal microscope (Zeiss LSM 880 Airyscan Two-Photon Confocal Microscope, Carl Zeiss AG). Cell viability was evaluated based on the distribution of calcein-AM-positive (live) and ethidium homodimer-1-positive (dead) cells within the organoids.

### Organoid plating on microelectrode arrays

Extracellular recordings were performed using 60 channel titanium nitride microelectrode arrays (60MEA200/30iR Ti gr, Multi Channel Systems) containing 59 recording electrodes arranged in an 8 × 8 grid with an interelectrode spacing of 200 μm and an electrode diameter of 30 μm.

Prior to organoid plating, MEAs were cleaned with 1% Tergazyme solution, thoroughly rinsed with deionized water, and dried under a nitrogen stream. The arrays were subsequently plasma treated for 5 min and coated with 0.1% polyethylenimine (PEI) for 30 min. Following extensive washing with deionized water and drying inside a biosafety cabinet, the MEAs were coated with 20 μg/ml laminin for 45 min at room temperature.

Cerebral organoids, cultured for approximately 3 months and interfaced with plasmonic fluor (PF) nanostructures, were positioned at the center of the electrode array. A 10 μL droplet of Matrigel was applied to immobilize the organoid, followed by incubation at 37 °C for 5 min to allow gelation. Subsequently, 300-400 μL of prewarmed maturation medium was gently added to each MEA. Organoids were maintained on the arrays for one week before electrophysiological recordings, with 50% medium exchange every two days.

### Multielectrode array recording and spike detection

Extracellular electrophysiological activity was recorded using an MEA2100 Mini System (Multi Channel Systems). Signals from all 59 recording electrodes were acquired simultaneously at a sampling frequency of 10 kHz. During recordings, the MEAs were maintained at 37 °C and under a 5% $CO_2$ atmosphere using an environmental control chamber (MEA2100 $CO_2$ C, Multi Channel Systems). Organoids were allowed to equilibrate in the recording chamber for 10 min prior to data acquisition.

Raw voltage traces were exported and processed using custom MATLAB scripts (MathWorks). To correct for the acquisition gain, the recorded signals were divided by a factor of 10 prior to further analysis. Signals from each channel were high pass filtered using a second order Butterworth filter with a cutoff frequency of 300 Hz. Zero phase filtering was performed using forward and reverse filtering to avoid phase distortion.

Extracellular spikes were detected independently from each recording channel using a threshold-based approach.[3] Detection thresholds were calculated as:

$$Threshold = 5 \times \frac{median(|filtered\ signal|)}{0.6745}$$

Negative voltage deflections exceeding the threshold were identified as spike events. A minimum interspike interval of 3 ms was imposed during spike detection to prevent multiple detections of the same event.

Spike times were converted into binary spike trains and used for subsequent analyses. For each recording, the mean firing rate of individual electrodes was calculated over the entire recording period. Electrodes exhibiting an average firing rate greater than 0.1 spikes $s^{-1}$ were classified as active channels and included in all subsequent analyses. Population firing rate, burst dynamics, inhibition, rebound activity, recovery dynamics, and network state classification were calculated exclusively from active channels using custom MATLAB scripts.

### Photothermal modulation of organoids

Following one week of culture on microelectrode arrays, organoids were incubated in BrainPhys neuronal medium (final volume 15mL, cat. 05795, STEMCELL Technologies) supplemented with NeuroCult SM1 neuronal supplements (300 µl, cat. 05711, STEMCELL Technologies), N2 supplement-A (150 µl, cat.

07152, STEMCELL Technologies), BDNF (100 μg/ml, cat. 78005, STEMCELL Technologies), GDNF (100 μg/ml, cat. 78058, STEMCELL Technologies), dibutyryl-cAMP (1 mM cat. 100-0244, STEMCELL Technologies), ascorbic acid (200 nM, cat. 100-1040, STEMCELL Technologies) and D-glucose solution (10 mM, cat. A2494001, Gibco) for 90 min prior to electrophysiological recordings. MEAs were transferred to the recording system and allowed to equilibrate for 10 min within the environmental chamber before data acquisition.

Photothermal stimulation was performed using a 685 nm laser aligned to the center of the microelectrode array. For power dependent experiments, organoids were stimulated at power densities of 7.5, 10, 12, 14, and 15 mW $mm^{-2}$ while maintaining a constant illumination duration of 20 s. For duration dependent experiments, organoids were stimulated for 15, 20, 25, 30, or 40 s at a fixed power density of 14 mW $mm^{-2}$. The 14 mW $mm^{-2}$, 20 s condition was common to both series and was recorded separately within each series, resulting in nine unique stimulation conditions. Power- and duration-dependent results were analyzed using the recordings from the corresponding series.

Each recording consisted of an initial laser OFF period followed by three consecutive laser ON periods interleaved with laser OFF periods (OFF-ON-OFF-ON-OFF-ON-OFF). Laser ON and OFF durations were maintained at a 1:3 ratio. Neural activity was recorded continuously throughout the entire recording session, including all stimulation and recovery periods. A 10 min interval was maintained between successive stimulation conditions. No electrophysiological recordings were acquired during this inter-condition interval.

### Electrophysiological analysis of photothermal modulation

Multielectrode array (MEA) recordings were sampled at 10 kHz and analyzed using custom MATLAB scripts. Spike trains from each electrode were binned into 50 ms intervals and converted to firing-rate traces. Only active electrodes exhibiting a mean firing rate greater than 0.1 Hz over the recording period were included in subsequent analyses. For each stimulation condition, three repeated stimulation epochs within each of three independent organoids were analyzed and averaged.

To quantify the effects of photothermal stimulation on spontaneous network activity, the population firing rate was calculated as the mean firing rate across all active electrodes. Baseline activity was defined as the period immediately preceding laser onset, while stimulation activity corresponded to the laser-on period. The percentage change in firing rate was calculated as

$$\Delta FR(\%) = \frac{FR_{stim} - FR_{base}}{FR_{base}} \times 100\%$$

where $FR_{base}$ and $FR_{stim}$ denote the mean population firing rates during the baseline and stimulation periods, respectively. To further characterize network suppression, the fraction of inhibited channels was calculated as the percentage of active electrodes exhibiting a firing-rate reduction greater than 30% relative to baseline. To assess whether individual electrodes exhibited progressively stronger inhibition with increasing stimulation power (or duration), the firing-rate change of each electrode was calculated relative to its baseline activity. Spearman rank correlation coefficients were then computed between the ordered stimulation conditions and the corresponding channel-wise firing-rate changes. Negative correlation values indicate electrodes exhibiting progressively stronger inhibition with increasing stimulation strength, whereas positive values indicate progressively increased activity.

Population bursts were detected from the population firing-rate trace using a robust threshold derived from baseline activity.[4,5] The burst threshold was defined as

$$Pop.\, burst\ threshold = median(FR_{base}) + 2.5\ X\ median(|FR_{base} - median(FR_{base})|)$$

where the second term represents the median absolute deviation of the baseline firing-rate distribution, a robust measure of dispersion less sensitive to outlier activity than the standard deviation.[6] A burst was defined as a continuous period during which the population firing rate exceeded burst threshold for at least 200 ms. For each detected burst, the burst amplitude was defined as the peak population firing rate occurring within the burst window.

Several burst-related parameters were extracted during stimulation. The time to burst cessation $t_{burst,\ stop}$ was defined as the interval between stimulation onset and the final detected burst occurring during stimulation. Burst strength was quantified using the normalized burst amplitude,

$$Norm.\, burst\ amp = \frac{median(A_{cond})}{median(A_{base})}$$

where $A_{cond}$ and $A_{base}$ denote burst amplitudes (peak population firing rate within each detected burst window) measured during stimulation or post stimulation and baseline periods, respectively.

Recovery dynamics were analyzed following laser termination. Recovery time was defined as the interval between stimulation offset and the occurrence of the first burst whose amplitude exceeded 75% of the median baseline burst amplitude. The post-stimulation period was subsequently divided into an early recovery window, extending from stimulation offset to recovery time, and a post-recovery window, extending from recovery time to the end of the trial. Within each window, mean firing rate (population firing rate averaged over the entire window), burst frequency, and normalized burst amplitude were quantified. Burst frequency was calculated as the number of detected bursts divided by the duration of the analysis window.

To quantify the spatial extent of burst propagation, channel recruitment was calculated. For each burst, participating electrodes were identified as active channels generating at least one spike within the burst window. Channel recruitment was defined as

$$Channel\ recruitment = \frac{N_{burst}}{N_{active}}$$

where $N_{burst}$ is the number of participating electrodes and $N_{active}$ is the total number of active electrodes in the recording. A channel recruitment value approaching unity therefore indicates widespread recruitment of the network during bursting.

Channel-level responses were also examined by comparing the firing rate of each electrode with its baseline value. Electrodes exhibiting a firing-rate decrease greater than 30% relative to baseline were classified as suppressed channels, whereas electrodes exhibiting a firing-rate increase greater than 30% were classified as rebound channels. The percentages of suppressed and rebound channels were calculated separately for early recovery window and post recovery window.

To evaluate whether different stimulation conditions recruited distinct subsets of channels during recovery, similarity in rebound channel identity was quantified using the Jaccard index,

$$J(A, B) = \frac{|A \cap B|}{|A \cup B|}$$

where A and B represent the sets of rebound channels identified during recovery period under two stimulation conditions. Pairwise Jaccard similarity was calculated across all power conditions, all duration conditions, and the full combined set of conditions to assess the degree of overlap in rebound channel recruitment.

### Principal component analysis of recovery trajectories

To visualize how different optical inputs moved each organoid through network state space after modulation, we applied principal component analysis (PCA) to population activity during the recovery period. PCA was performed separately for each organoid. The analysis included all stimulation conditions used for classification. Binary spike trains from active channels were binned at 10 ms, converted to firing rates, and smoothed with a Gaussian kernel ($\sigma = 100$ ms). Firing rates were z-scored for each channel using the mean and standard deviation of baseline activity pooled across all trials of that organoid. Principal components were fit to the normalized activity from the first 5 s after laser offset, pooled across all trials and conditions. Activity from each trial was projected onto the first three principal components and aligned to laser offset. The three trials of each condition were then averaged to give one recovery trajectory per condition. PCA was used to visualize the recovery trajectories, and decoding of the stimulation input was evaluated with the classification analysis described below.

### Classification analysis

Network state classification was performed using a template matching approach based on cosine similarity. Spike trains from active channels were converted into binary activity matrices and binned using 10 ms time bins. For decoding analyses, channels exhibiting baseline firing rates greater than 0.1 Hz across all stimulation conditions were included. For the power- and duration-dependent experiments (Fig. 4G, H; Supplementary Fig. 11), each of the nine unique stimulation conditions was treated as one input class, with the power-series recording used for the shared 14 mW $mm^{-2}$, 20 s condition.

Neural activity during the recovery period was represented as channel by time binary activity matrices. To account for differences in baseline activity across channels, activity values were normalized using z score normalization based on pooled baseline activity recorded before photothermal stimulation.

Classification performance was evaluated using a leave one trial out cross validation framework. For each iteration, one trial from each stimulation condition was withheld as the test set, while the remaining trials were used to construct condition specific templates. Template vectors were generated by averaging the training trials belonging to each stimulation condition. This procedure was repeated until every trial had served as the test sample once.

For each analysis window, the channel by time activity matrix was reshaped into a one-dimensional feature vector. Cosine similarity was then calculated between the feature vector of the test trial $S$ and each condition specific template vector $T$ according to

$$Cosine\ similarity = \frac{S \cdot T}{|S||T|}$$

where $S \cdot T$ denotes the dot product between the two vectors and $|S|$ and $|T|$ represent their euclidean norms. The stimulation condition corresponding to the highest cosine similarity value was assigned as the predicted class. Classification accuracy was calculated as the percentage of correctly classified trials across all cross-validation iterations.

To evaluate the temporal evolution of network state separability, cumulative decoding analyses were performed using progressively increasing recovery windows beginning at stimulus offset. At each time point, classification accuracy was calculated using neural activity accumulated from the start of the recovery period to the corresponding analysis window. Confusion matrices were generated from the predicted and true class labels to visualize classification performance across stimulation conditions.

### Pharmacological validation of neural activity

To confirm that the recorded electrophysiological activity originated from neuronal action potentials, organoids were treated with tetrodotoxin (TTX; cat. ab120055, Abcam), a voltage-gated sodium channel blocker. Spontaneous network activity was first recorded for 5 min in BrainPhys medium to establish baseline activity. TTX was then added to the culture medium at a final concentration of 1 μM and the organoids were incubated for 30 min under standard culture conditions. Following incubation, spontaneous network activity was recorded for an additional 5 min. The effect of TTX treatment was evaluated by comparing the mean population firing rate before and after TTX administration.

### Electroantennogram recording

EAG recordings were performed as previously described.[7] Briefly, an antenna was excised from a locust (Schistocerca americana) and placed between two gold contact pads patterned on a glass substrate, with each end of the antenna embedded in the conductive gel (Spectra 360). Signals were amplified with a gain of 100 (Model 440, Brownlee Precision) and acquired at 15 kHz using a custom MATLAB program. Odors (hexanol, benzaldehyde, citral, isoamyl acetate, and cyclohexanol; 1% v/v in paraffin oil) were delivered into a desiccated air stream (0.75 L $min^{-1}$) using a pneumatic pico-pump (PV-820, WPI). Each odor was presented as a 4 s pulse in five repeated 40 s trials.

### EAG conversion to photothermal modulation

EAG signals were analyzed using custom MATLAB scripts. Each trial was low-pass filtered using a second order Butterworth filter with a cutoff frequency of 10 Hz, applied in the forward and reverse directions to avoid phase distortion, and baseline corrected by subtracting the mean signal over the 2 s preceding odor onset. A trial was classified as responsive when the signal remained above three times the baseline standard deviation for at least 300 ms during odor delivery. For each responsive trial, two features were extracted within the odor delivery window. The peak amplitude was defined as the 98th percentile of the signal, which is less sensitive to transient noise than the maximum. The rising slope was obtained by linear regression of the signal between the first crossings of 20% and 80% of the peak amplitude. Non-responsive trials were assigned a peak amplitude of zero. Odor-level features were obtained by averaging the peak amplitude across all five trials and the rising slope across responsive trials.

Odor-level features were converted into stimulation parameters using a linear mapping,

$$P = P_{min} + (P_{max} - P_{min}) \times \frac{A}{A_{max}}$$

$$t = t_{min} + (t_{max} - t_{min}) \times \frac{S}{S_{max}}$$

where $A$ and $S$ denote the peak amplitude and rising slope of an odor, and $A_{max}$ and $S_{max}$ denote the largest values among responsive odors. Optical power was mapped between $P_{min}$ = 7.5 mW $mm^{-2}$ and $P_{max}$ = 15 mW $mm^{-2}$, and illumination duration was mapped between $t_{min}$ = 20 s and $t_{max}$ = 35 s and rounded to the nearest second. Odors that evoked no response in any trial were assigned to a separate null input (7.5 mW $mm^{-2}$, 15 s). Mapped optical powers were converted to laser driving current by linear interpolation of the laser calibration (3.0 to 3.4 A, corresponding to 7.5 mW $mm^{-2}$ to 15 mW $mm^{-2}$) and rounded to the 0.02 A resolution of the laser driver. Individual trials were mapped using the same anchors to show trial-to-trial variability (Supplementary Fig. 13A).

For each mapped input, the recording consisted of an initial laser OFF period followed by five laser ON periods interleaved with laser OFF periods, with laser ON and OFF durations maintained at a 1:2 ratio. Mapped inputs were classified as described in the classification analysis, with the following settings. Spike trains were binned at 5, 10, 50, 100, and 200 ms to evaluate the effect of temporal resolution, and 50 ms bins were used for subsequent analyses. Spike counts were converted to firing rates, and channels with a mean firing rate greater than 0.1 Hz in every mapped-input recording were included. Activity was z-score normalized using baseline activity pooled across all trials of each organoid, with the baseline defined as the period preceding each laser onset of length equal to the illumination duration. Cumulative accuracy was calculated from stimulus offset in 50 ms increments up to 10 s. Confusion matrices were calculated from activity in the first 1.15 s after stimulus offset, normalized within each input class, and averaged across organoids with equal weight.

### NfL and GFAP plasmon-enhanced fluorescence-linked immunosorbent assays (p-FLISA)

To assess neurodegeneration, organoids were assigned to three groups (n = 6 organoids per group): PF-incubated organoids with photothermal modulation (laser + NPs), PF-incubated organoids that were not illuminated (NPs), and pristine organoids that received identical illumination (laser). All organoids were cultured on MEAs for one week, and modulation was performed after an overnight half medium change at 15 mW $mm^{-2}$ for 40 s, delivered as three ON periods with the same ON–OFF timing used in the parametric experiments. Culture medium (~50 µL) was collected from each MEA immediately before modulation and 24 h and 48 h after modulation and replaced with an equal volume of fresh medium. No additional medium exchange was performed during the 48 hours period. Samples were stored at -80°C until analysis.

Neurofilament light chain (NfL) and glial fibrillary acidic protein (GFAP) concentrations were quantified using plasmon-enhanced fluorescence-linked immunosorbent assays (p-FLISAs).[8] A Human Neurology Duplex Kit (NROAH; Brightest Bio LLC) was used for simultaneous measurement of both biomarkers. The assay was performed as per the manufacture’s guideline. Organoid culture supernatants were diluted 50-fold to ensure that NfL and GFAP concentrations fell within the quantifiable ranges of the respective assays. Diluted samples were added to microtiter wells and incubated for 3 h. Following incubation with the detection-antibody cocktail and plasmonic-fluor reporter, the duplex plate was scanned using a Brightest Bio plate reader. The calibration curve was generated from a Brightest Bio plate reader. Fluorescence signals were converted to concentrations using standard curves, and only values falling within the lower and upper limits of quantification were used (Fig. 6A).

Relative fold changes were calculated as $C_{24}/C_0$ for the first 24 h and $C_{48}/C_{24}$ for the next 24 h, where $C_0$, $C_{24}$ and $C_{48}$ denote concentrations before, 24 h after, and 48 h after modulation.

### Statistical analysis

Statistical comparisons used two-tailed t-tests in MATLAB (MathWorks), with Holm-Bonferroni correction for multiple comparisons within each experiment.[9] Measurements compared within the same organoid across epochs, such as burst amplitude and mean firing rate during baseline, recovery, and post-recovery periods, were compared using paired t-tests. Measurements compared between independent samples, including the three immunoassay groups, which comprised separate organoids, were compared using two-sample t-tests. Significance was defined as $P < 0.05$ ($*P < 0.05$, $**P < 0.01$).

Sample sizes are indicated in individual figure legends. Electrophysiological data reflect three repeated stimulation epochs averaged within each of three independent organoids, so the organoid is the experimental unit; immunoassay data reflect six independent organoids per group. Data are reported as mean ± SEM, except in Figure 6 and Supplementary Figure 14, where data are shown as mean ± SD.

### Supplementary figures

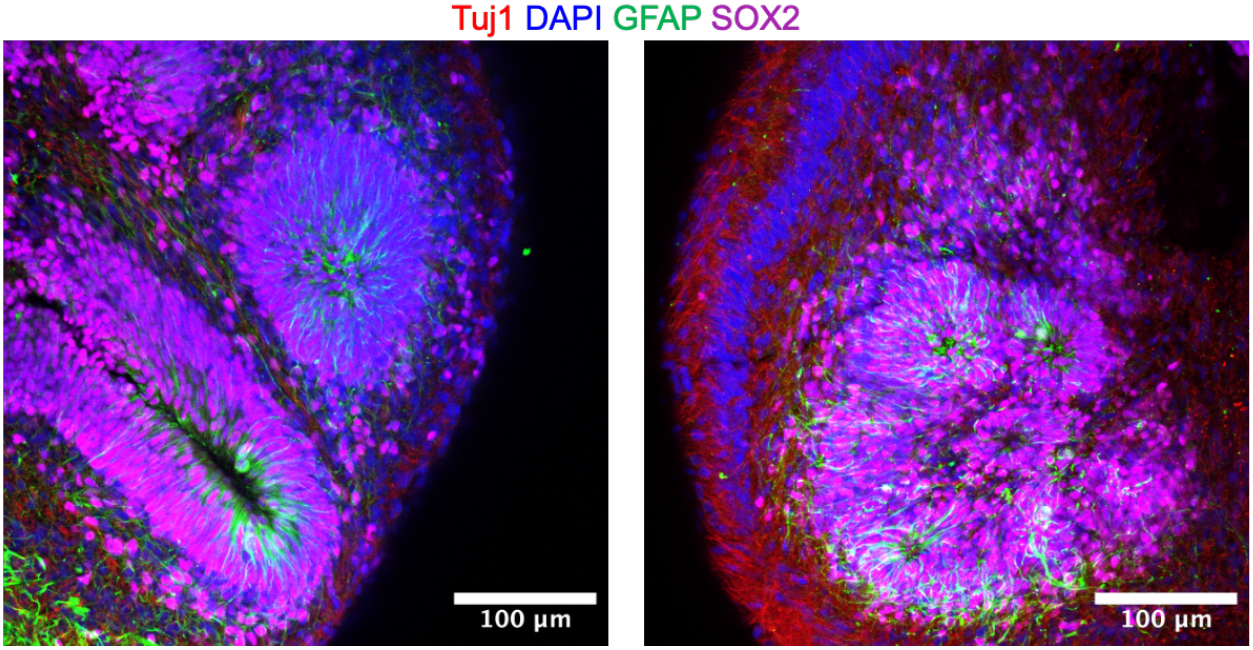


**Supplementary Figure 1.** Cross-sectional image of cerebral organoids, showing SOX2 lined ventricular-like zones and layered structures.

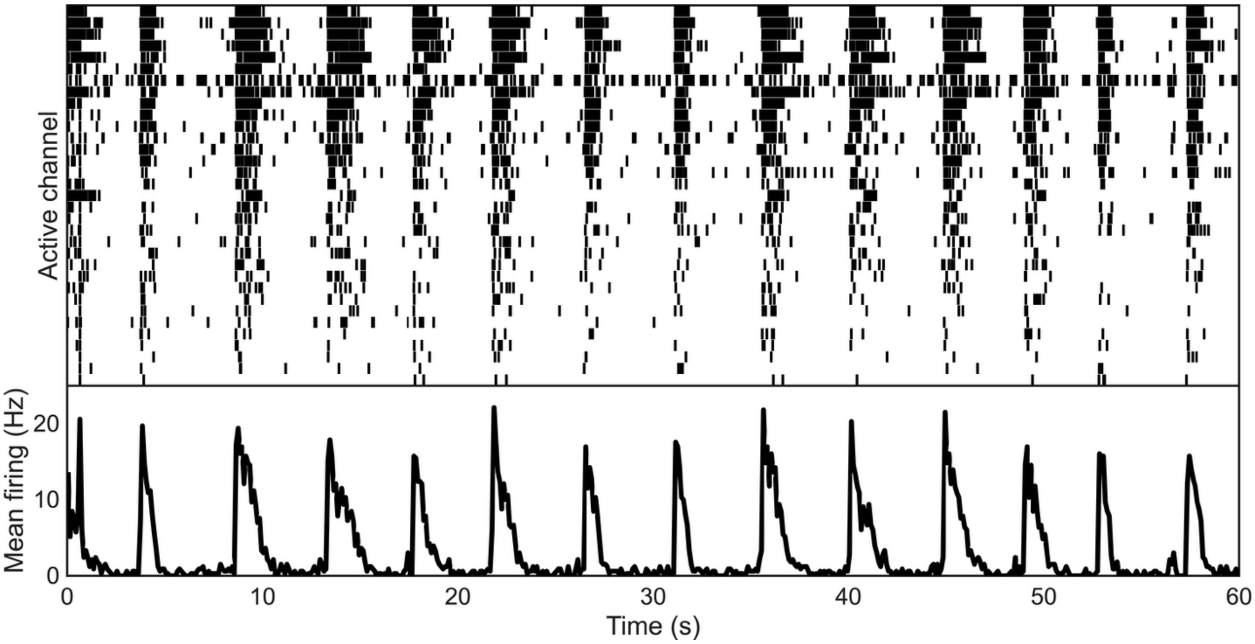


**Supplementary Figure 2.** Representative spontaneous network activity in a cerebral organoid. Raster plot showing spike activity across top 40-active MEA channels (top) and the corresponding population mean firing rate (bottom) during a representative 60 s recording.

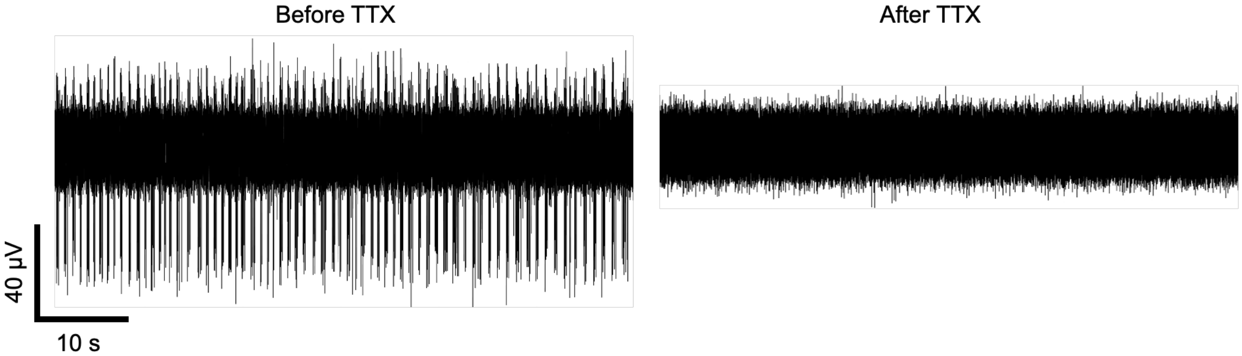


**Supplementary Figure 3.** Representative extracellular voltage traces recorded from the same organoid before (left) and 30 min after treatment with 1 μM TTX (right).

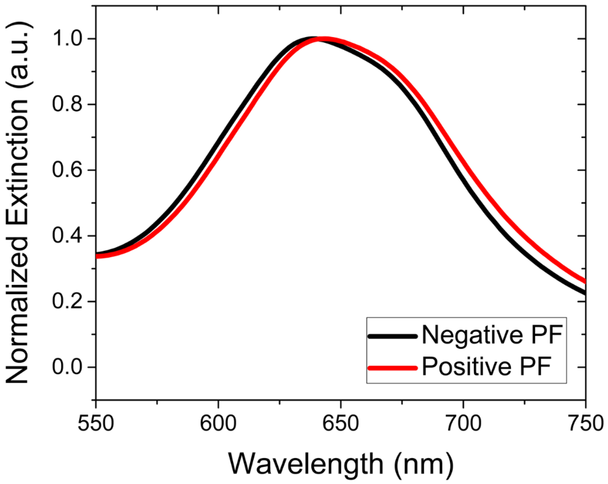


**Supplementary Figure 4.** Zoom-in Extinction spectra of positively and negatively charged plasmonic-fluor.

Tuj1 DAPI GFAP PFs (+ve)

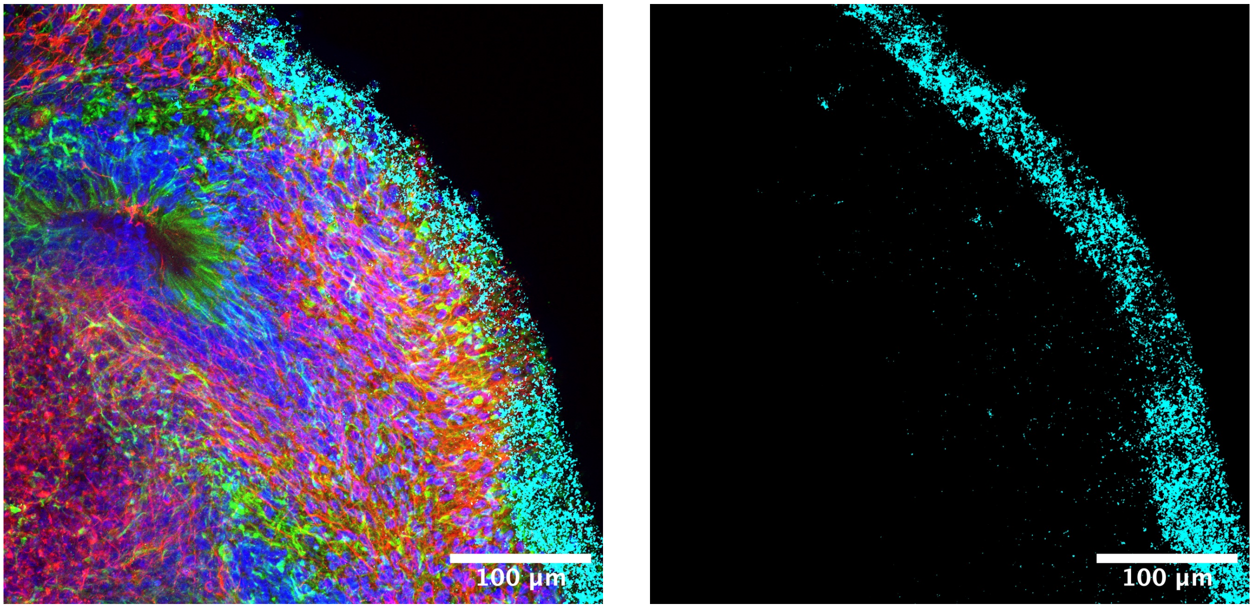


**Supplementary Figure 5.** Cross-sectional image of positively charged PFs interaction with cerebral organoids.

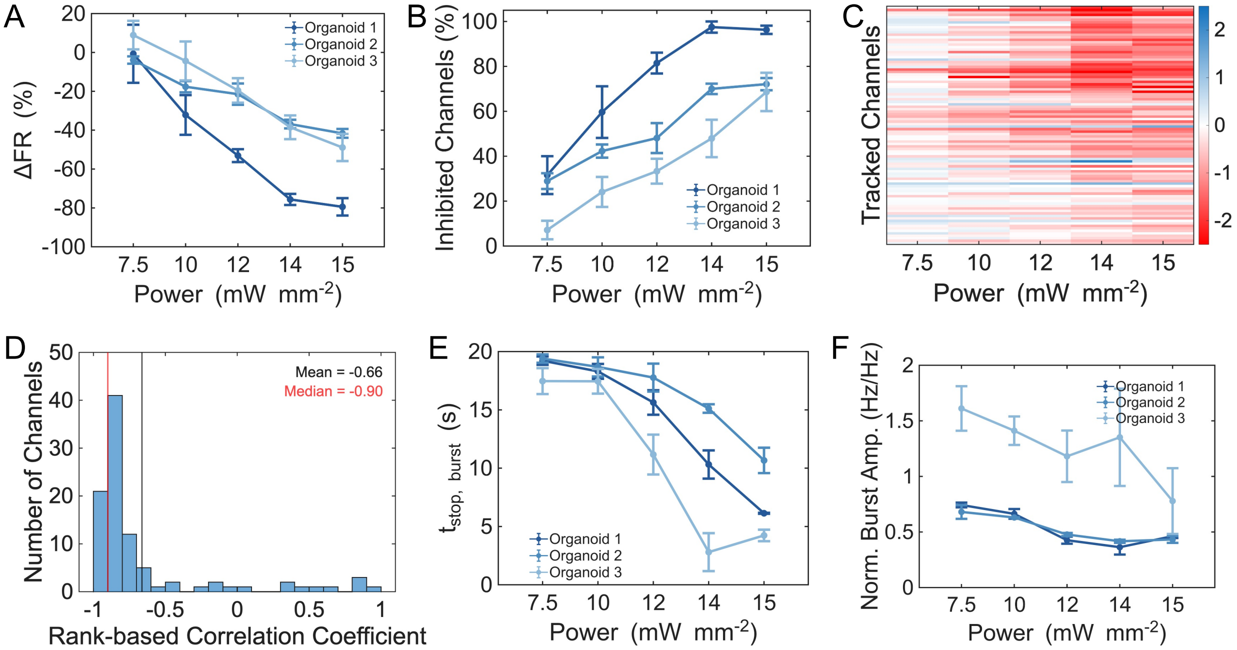


**Supplementary Figure 6.** Power-dependent modulation of spontaneous network activity in cerebral organoids. (A) Change in firing rate during photothermal modulation as a function of optical power for three individual organoids. Increasing optical power progressively suppressed spontaneous firing. (B) Percentage of inhibited channels across optical powers. Higher optical power recruited a larger fraction of inhibited electrodes, indicating widespread network suppression. (C) Heatmap of tracked-channel responses across power conditions, normalized relative to each channel. Each row represents a tracked channel, and each column corresponds to a stimulation power, illustrating progressively stronger suppression with increasing power. (D) Distribution of Spearman rank correlation coefficients comparing channel activity patterns among increasing optical power across all tracked channels. The predominantly negative correlations (mean = −0.66, median = −0.90) indicate graded suppression of network activity during photothermal modulation. (E) Time to burst cessation as a function of optical power. Increasing power shortened the time to burst cessation, demonstrating faster inhibition of spontaneous network bursting. (F) Normalized burst amplitude during photothermal modulation across optical powers. Burst amplitude decreased with increasing optical power, consistent with progressive attenuation of synchronized network activity. Data are presented as mean ± SEM from three independent organoids.

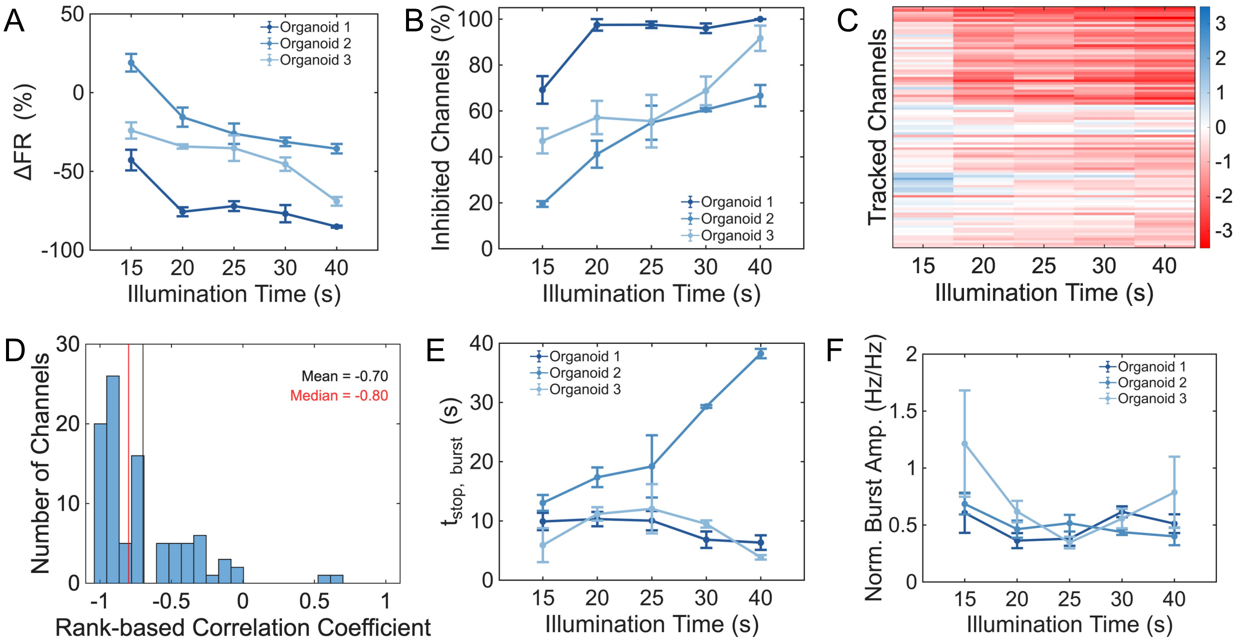


**Supplementary Figure 7.** Illumination time-dependent modulation of spontaneous network activity in cerebral organoids. (A) Change in firing rate during photothermal modulation as a function of illumination time for three individual organoids. Increasing illumination time progressively suppressed spontaneous firing. (B) Percentage of inhibited channels across illumination time. Higher illumination time recruited a larger fraction of inhibited electrodes, indicating widespread network suppression. (C) Heatmap of tracked-channel responses across power conditions, normalized relative to each channel. Each row represents a tracked channel, and each column corresponds to an illumination time, illustrating progressively stronger suppression with increasing illumination time. (D) Distribution of Spearman rank correlation coefficients comparing channel activity patterns among increasing illumination time across all tracked channels. The predominantly negative correlations (mean = −0.70, median = −0.80) indicate graded suppression of network activity during photothermal modulation. (E) Time to burst cessation as a function of illumination time. Time to burst cessation is less sensitive to increasing illumination time during modulation. (F) Normalized burst amplitude during photothermal modulation across illumination times. Burst amplitude remained unchanged with increasing illumination time. Data are presented as mean ± SEM from three independent organoids.

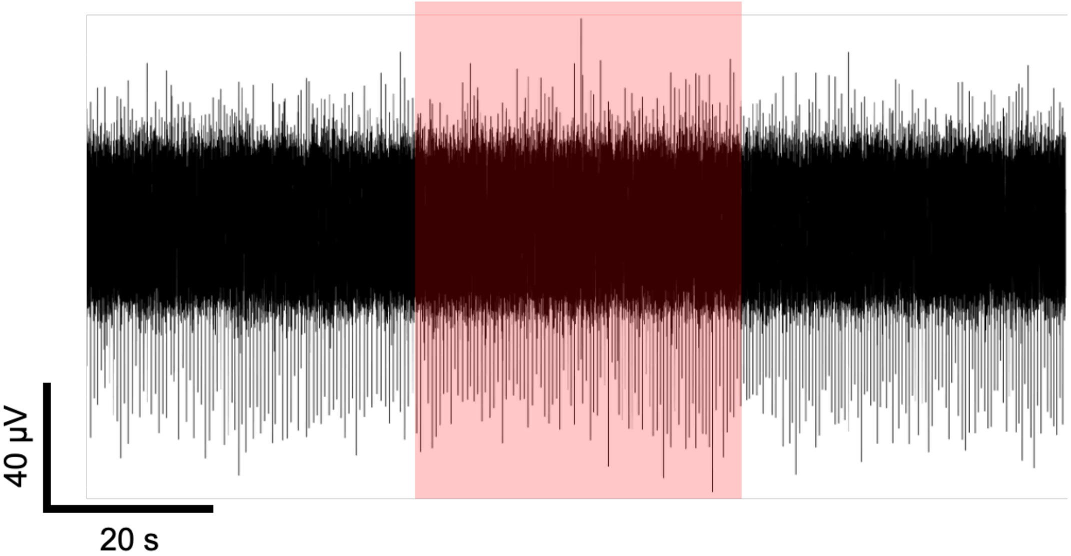


**Supplementary Figure 8.** Representative extracellular voltage traces recorded from organoid in the absence of PFs incubation with optical modulation. during optical illumination. The shaded red region indicates the laser stimulation period (15 mW $mm^{-2}$, 40 s). No detectable changes in spontaneous extracellular activity were observed in organoids without PF treatment.

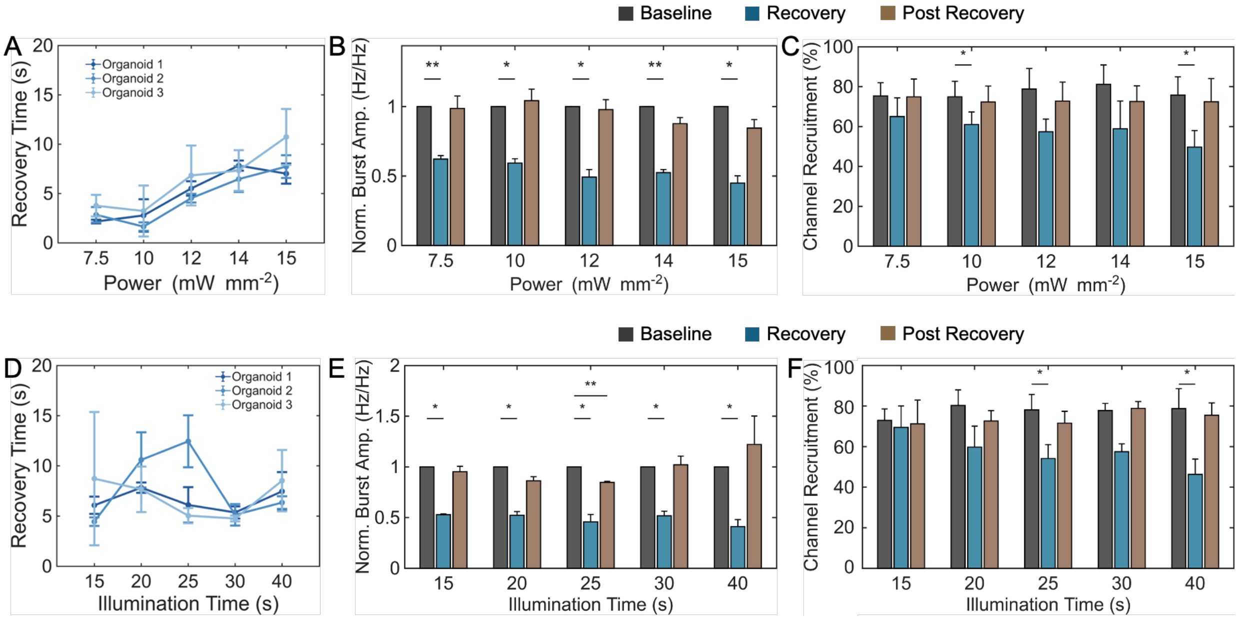


**Supplementary Figure 9.** Burst-based recovery dynamics following photothermal modulation. (A) Recovery time of spontaneous network bursting following photothermal stimulation as a function of optical power for three individual organoids. Recovery time generally increased with increasing optical power, indicating that stronger photothermal inhibition prolonged the return of coordinated bursting activity. (B) Normalized burst amplitude during the baseline, recovery, and post-recovery epochs across optical powers. Burst amplitude was significantly reduced during the recovery period and returned to baseline levels after recovery, demonstrating reversible suppression of network coordination. (C) Percentage of channels participating in network bursts (channel recruitment) during baseline, recovery, and post-recovery epochs for different optical powers. Channel recruitment transiently decreased during recovery and recovered toward baseline following network restoration. (D) Recovery time following photothermal modulation as a function of illumination duration for three individual organoids. Longer illumination durations produced variable but generally prolonged recovery times across organoids. (E) Normalized burst amplitude during baseline, recovery, and post-recovery epochs across illumination durations. Burst amplitude was consistently reduced during the recovery period and largely recovered during post-recovery time. (F) Fraction of channels recruited into network bursts during baseline, recovery, and post-recovery epochs for different illumination durations. Channel recruitment decreased during the recovery phase and largely recovered after network activity resumed. Data are presented as mean ± SEM from three independent organoids. Statistical significance was determined using paired t-tests with Holm-Bonferroni correction; *$P < 0.05$, **$P < 0.01$.

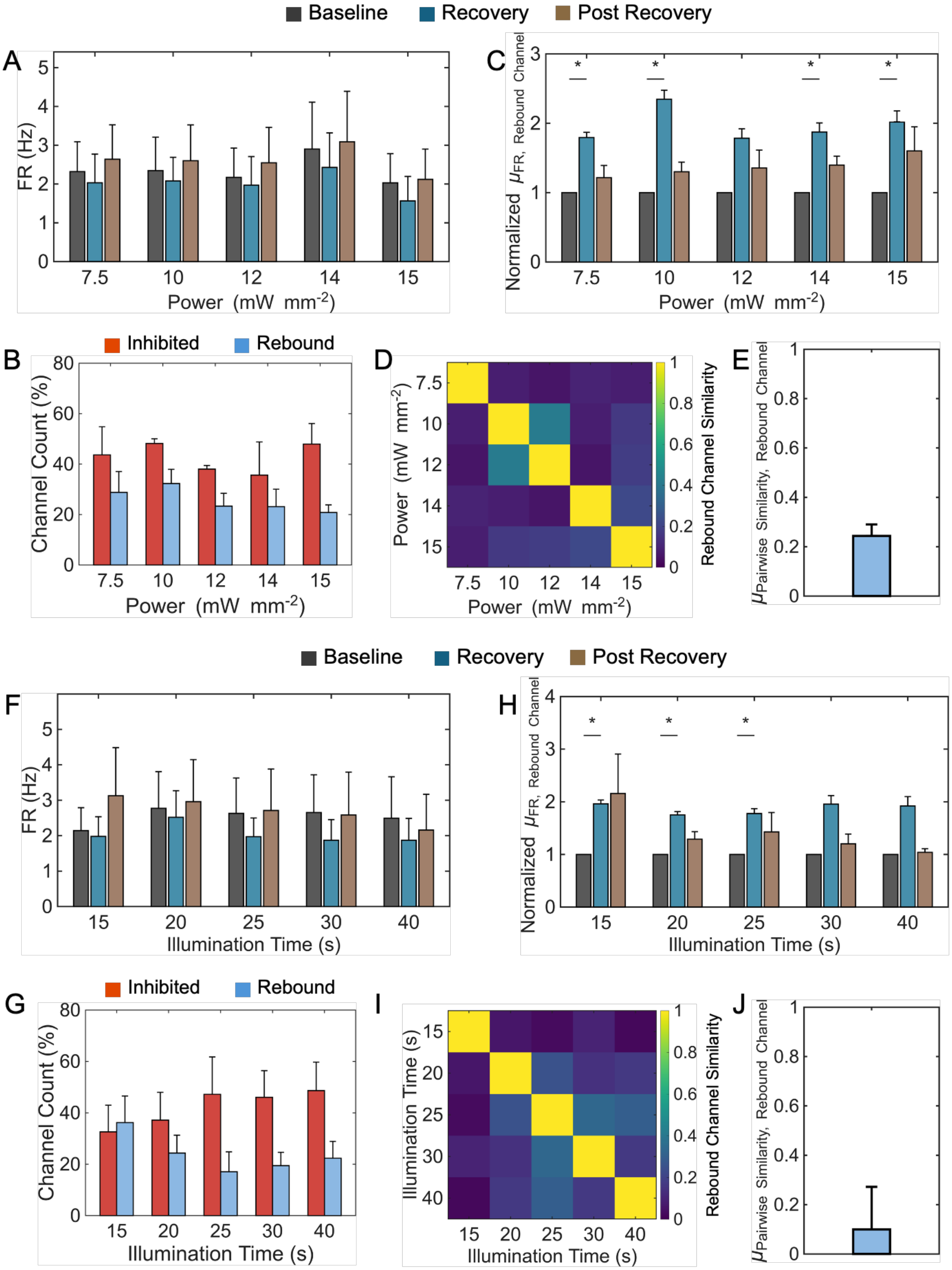

Baseline
Recovery
Post Recovery
A
FR (Hz)
0 1 2 3 4 5
7.5 10 12 14 15
Power (mW $mm^{-2}$)
C
Normalized $\mu_{FR, Rebound Channel}$
0 1 2 3
* * * *
7.5 10 12 14 15
Power (mW $mm^{-2}$)
Inhibited
Rebound
B
Channel Count (%)
0 20 40 60 80
7.5 10 12 14 15
Power (mW $mm^{-2}$)
D
Power (mW $mm^{-2}$)
7.5 10 12 14 15
7.5 10 12 14 15
Power (mW $mm^{-2}$)
0 0.2 0.4 0.6 0.8 1
Rebound Channel Similarity
E
$\mu_{Pairwise Similarity, Rebound Channel}$
0 0.2 0.4 0.6 0.8 1
Baseline
Recovery
Post Recovery
F
FR (Hz)
0 1 2 3 4 5
15 20 25 30 40
Illumination Time (s)
H
Normalized $\mu_{FR, Rebound Channel}$
0 1 2 3 4
* * *
15 20 25 30 40
Illumination Time (s)
Inhibited
Rebound
G
Channel Count (%)
0 20 40 60 80
15 20 25 30 40
Illumination Time (s)
I
Illumination Time (s)
15 20 25 30 40
15 20 25 30 40
Illumination Time (s)
0 0.2 0.4 0.6 0.8 1
Rebound Channel Similarity
J
$\mu_{Pairwise Similarity, Rebound Channel}$
0 0.2 0.4 0.6 0.8 1

**Supplementary Figure 10.** Rebound channel characterization following photothermal modulation. (A) Population mean firing rate (FR) during the baseline, recovery, and post-recovery epochs across different optical powers, showing that overall firing activity did not differ significantly across epochs. (B) Percentage of inhibited and rebound channels as a function of optical power, showing the emergence of rebound channels for different optical power modulation. (C) Firing rate of rebound channels normalized to their respective baseline values across the recovery and post-recovery epochs for different optical powers. Rebound channels exhibited significantly elevated firing during the recovery period, consistent with transient compensatory activation following photothermal inhibition. (D) Pairwise similarity matrix of rebound channel identities across optical powers quantified using the Jaccard similarity index. Diagonal entries represent within-condition similarity, whereas off-diagonal values indicate limited overlap in rebound channel identities between different optical powers. (E) Mean pairwise Jaccard similarity of rebound channel identities across optical powers. The low average similarity indicates that different optical powers preferentially recruit distinct subsets of rebound channels. (F) Population mean firing rate (FR) during the baseline, recovery, and post-recovery epochs across different illumination durations. Mean network activity did not differ significantly during recovery and post-recovery period. (G) Percentage of inhibited and rebound channels as a function of illumination duration. (H) Baseline-normalized firing rate of rebound channels during the recovery and post-recovery epochs across illumination durations. Rebound channels displayed transient increases in firing during recovery that diminished after network recovery. (I) Pairwise similarity matrix of rebound channel identities across illumination durations quantified using the Jaccard similarity index. Rebound channel composition remained largely condition dependent. (J) Mean pairwise Jaccard similarity of rebound channel identities across illumination durations, demonstrating low overall overlap of rebound channel populations across stimulation conditions. Data are presented as mean ± SEM from three independent organoids. Statistical significance was determined using paired two-tailed t-tests with Holm-Bonferroni correction; $*P < 0.05$.

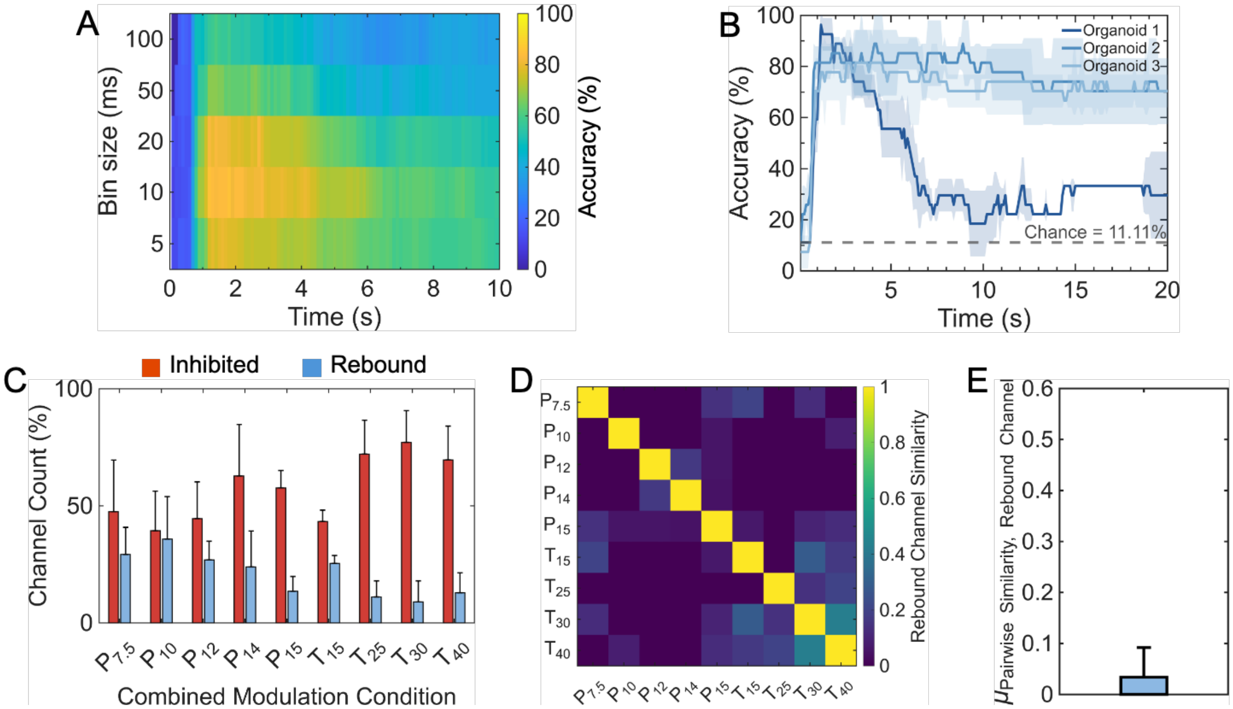


**Supplementary Figure 11.** Classification and rebound channel characterization across photothermal modulation conditions. (A) Classification accuracy as a function of decoder bin size and cumulative analysis time. Decoder performance was evaluated across temporal resolutions ranging from 5 to 100 ms, demonstrating that fine temporal binning (10-20 ms) produced the highest classification accuracy. (B) Cumulative decoding accuracy over time for three independent organoids using the optimal decoder parameters. Classification accuracy increased rapidly following recovery onset and peaked within the first few seconds (~2 sec) in all organoids. (C) Percentage of inhibited and rebound channels across all photothermal modulation conditions, including optical power (P) and illumination time (T). Although the proportion of inhibited channels varied substantially with stimulation condition, rebound channels consistently represented a smaller subset of the recorded network. (D) Pairwise similarity matrix of rebound channel identities across all optical power and illumination time conditions quantified using the Jaccard similarity index. Rebound channel identities exhibited high within-condition similarity but minimal overlap between different photothermal modulation conditions, indicating condition-specific recruitment of rebound channel populations. (E) Mean pairwise Jaccard similarity of rebound channel identities across all photothermal modulation conditions. The low average similarity demonstrates that distinct optical power and illumination time combinations recruit largely non-overlapping rebound channel populations. Data are presented as mean ± SEM from three independent organoids.

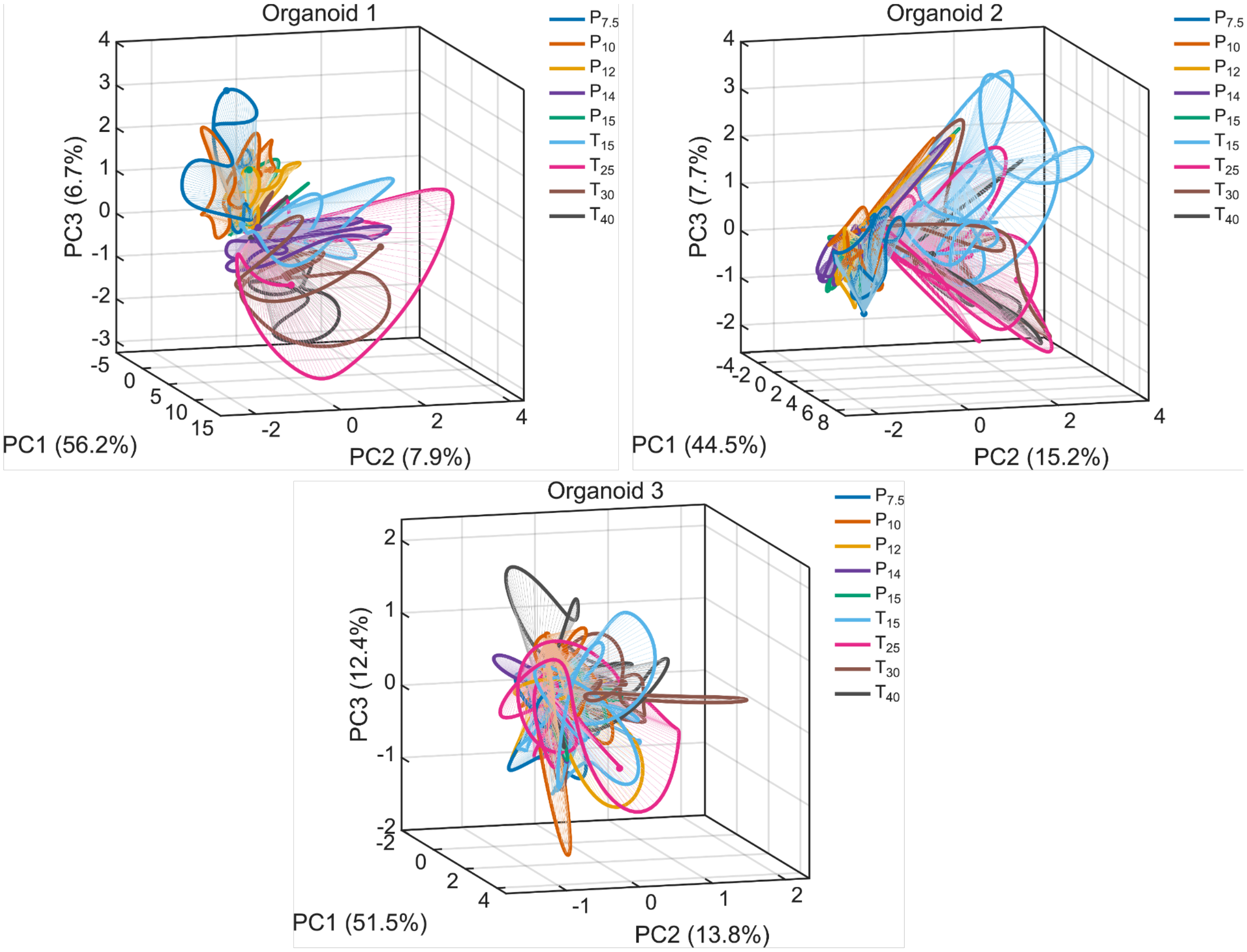


**Supplementary Figure 12.** Population activity during the first 5 s after laser offset, projected onto the first three principal components (PCs) for each organoid. Each line is the trial-averaged trajectory for one of the stimulation conditions.

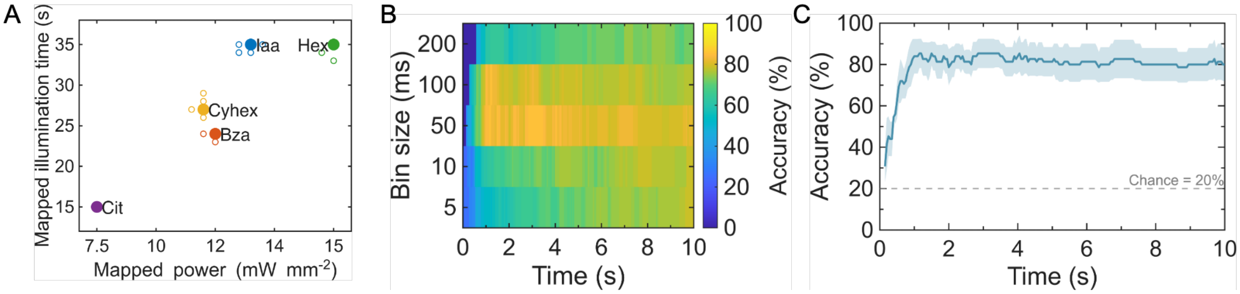


**Supplementary Figure 13.** Classification characterization for organoid neural responses due to photothermal modulation, mapped from odor-evoked EAG responses. (A) Mapped power and illumination time based on a linear mapping; (B) Classification accuracy as a function of decoder bin size and cumulative analysis time. Decoder performance was evaluated across temporal resolutions ranging from 5 to 200 ms. demonstrating that medium temporal binning (~50 ms) produced the highest classification accuracy; (C) Time-resolved classification accuracy of recovery activity patterns (n = 3 organoids responses). Distinct photothermal inputs, mapped from the odor-evoked EAG response, generated separable recovery trajectories with classification accuracy exceeding 80% within ~1 s of stimulus offset.

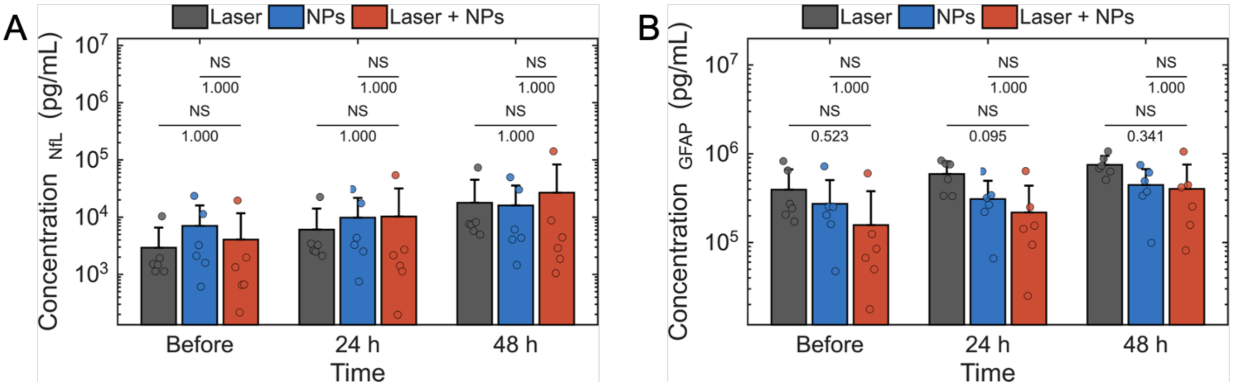


**Supplementary Figure 14.** Comparison of NfL and GFAP concentration for three independent groups. (A) NfL concentration, (B) GFAP concentration. Data are presented as mean ± SD from six independent organoids. Statistical significance was determined using two-tailed two-sample t-tests with Holm-Bonferroni correction; NS: not significant.
